# Lifespan map of human cortical electrophysiological dynamics

**DOI:** 10.64898/2026.12.20.775528

**Authors:** Wei Xu, Pan Liao, Xiuwen Wu, Hao Cheng, Bingjiang Lyu, Jia-Hong Gao

## Abstract

Human brain development and aging involve changes in structure and function that unfold on distinct timetables. Existing lifespan maps of human brain function rely largely on hemodynamic signals that reflect neuronal activity indirectly, leaving when and how cortical electrophysiology reorganizes across development and aging incompletely charted. Here, we analyze resting-state magnetoencephalography recordings from 2,524 healthy participants aged 6–94 years, assembled from 14 sites to map cortical electrophysiology across the lifespan. Using normative modeling, we chart 192 phenotypes spanning regional oscillatory activity, frequency-resolved functional connectivity, cross-frequency functional gradients and large-scale transient network dynamics, with increasing spatiotemporal scales and levels of organization. We reveal phenotype-specific turning points from childhood into late life, including multiple reversals within individual trajectories. Joint modeling of spectral and connectivity phenotypes delineates four lifespan stages separated near 12, 21 and 55 years, each with a distinct set of age-associated electrophysiological features. These findings bring directly measured neuronal activity into the lifespan blueprint of the human brain, providing a basis for studying individual variation and deviations in cortical electrophysiology across development and aging.

## INTRODUCTION

Human brain development and aging involve changes in brain structure and function that unfold on distinct timetables. Population brain charts have mapped lifespan trajectories of brain morphology and white-matter micro- and macrostructure (Bethlehem et al., 2022; Kim et al., 2026). Structural-connectome profiling has further identified topological turning points separating lifespan epochs with distinct patterns of network organization (Mousley et al., 2025). Functional magnetic resonance imaging (fMRI) studies have charted lifespan changes in hemodynamic functional connectivity and in the sensorimotor–association hierarchy (Sun et al., 2025; Taylor et al., 2026; Li et al., 2026). However, these advances leave open how cortical rhythms and their coordination develop and reorganize across life.

Addressing this question requires a direct measure of neuronal activity. Magnetoencephalography (MEG) records the magnetic fields generated by neuronal currents with millisecond resolution (Baillet, 2017) and adds information beyond that available from structural and functional MRI. It resolves neuronal oscillations and their interregional coupling by frequency band (Hillebrand et al., 2016; Vidaurre et al., 2018) and captures large-scale networks on the sub-second timescale at which they recur (Vidaurre et al., 2016; van Es et al., 2025). Electrophysiological and hemodynamic networks diverge most in transmodal association cortex, including brain regions with the most protracted maturation (de Pasquale et al., 2012; Shafiei et al., 2022; Sydnor et al., 2023). MEG also measures neuronal population activity independently of neurovascular coupling, which complements fMRI when age-related vascular changes complicate the interpretation of blood-oxygen-level-dependent (BOLD) signals (D’Esposito et al., 2003; Tsvetanov et al., 2015). Spatiotemporally resolved MEG therefore extends the lifespan blueprint to the frequency content, timing and cortical distribution of neuronal activity.

MEG characterizes cortical activity at several levels of organization. Regional spectra capture oscillatory rhythms and their aperiodic background (Fries, 2015; Donoghue et al., 2020). Frequency-resolved functional connectivity measures interregional coupling through correlations of oscillatory amplitude envelopes (Brookes et al., 2011; Hipp et al., 2012). Cortical gradients summarize regional differences in electrophysiological profiles and relate them to cortical microarchitecture (Shafiei et al., 2023). Transient brain states describe recurring network configurations that form structured sequences and cycles (Baker et al., 2014; Vidaurre et al., 2016; van Es et al., 2025). Profiling these levels together reveals how local activity relates to distributed interactions (Shafiei et al., 2023; Luppi et al., 2026). Applied across the lifespan, such multi-level analyses can establish whether the levels change in concert or on separate schedules.

Recent MEG studies have characterized lifespan variation in oscillatory power and other spectral features (Rempe et al., 2023; da Silva Castanheira et al., 2025; Zamanzadeh et al., 2026). Age effects also extend to frequency-resolved connectivity and to the organization of recurring network activity (Ruuskanen et al., 2026; van Es et al., 2025), and age-related changes in MEG power spectra replicate across datasets after accounting for brain anatomy and site effects (Quinn et al., 2026). How the timing of change compares across levels of organization, and when the combined electrophysiological profile undergoes broader reorganization, remain unresolved. A peak in a local rhythm need not coincide with maximal interregional coupling, and neither need mark a transition in the combined profile. Resolving these relationships requires multi-level profiling in the same participants, a large sample with broad age coverage and a unified framework for estimating lifespan trajectories and their turning points.

Here we assembled quality-controlled resting-state MEG recordings from 2,524 healthy participants aged 6–94 years from 16 studies conducted at 14 sites, to our knowledge the largest cohort for lifespan MEG phenotyping to date. We characterized 192 phenotypes across four electrophysiological hierarchies, namely regional oscillatory activity, frequency-resolved functional connectivity, cross-frequency functional gradients and large-scale transient network dynamics. Normative modeling identified phenotype-specific turning points, and joint modeling of spectral and connectivity phenotypes delineated broader stages of electrophysiological change. Turning points were staggered from childhood into late life, and 56 trajectories reversed direction more than once. Shared transitions near 12, 21 and 55 years separated four lifespan stages, each characterized by a different set of age-associated phenotypes, indicating that the composition of electrophysiological reorganization shifts throughout life. This map brings directly measured neuronal activity into the lifespan blueprint of the human brain and provides a foundation for investigating the timing of typical and atypical cortical development and aging.

## RESULTS

The final sample included 2,524 healthy participants aged 6–94 years (1,325 female and 1,199 male) from 16 studies conducted at 14 acquisition sites (Figs. 1a and 2a). We profiled four electrophysiological hierarchies of increasing spatial scale and level of organization, i.e., regional oscillatory activity, frequency-resolved functional connectivity, cross-frequency functional gradients and large-scale transient network dynamics (Fig. 1b). These yielded 192 participant-level summary measures, comprising 117 frequency, 18 connectivity, 8 gradient and 49 dynamics measures (Supplementary Material). Normative models accounted for nonlinear age effects, sex and site, and multivariate profiles of power maps, connectomes, gradients and state asymmetries were compared across 12 age groups (Fig. 1c). We identified peaks and troughs (turning points) in individual phenotypes and, separately, shared transitions in the pace of change across spectral and connectivity phenotypes. All trajectories describe cross-sectional age associations.

**Fig. 1.**
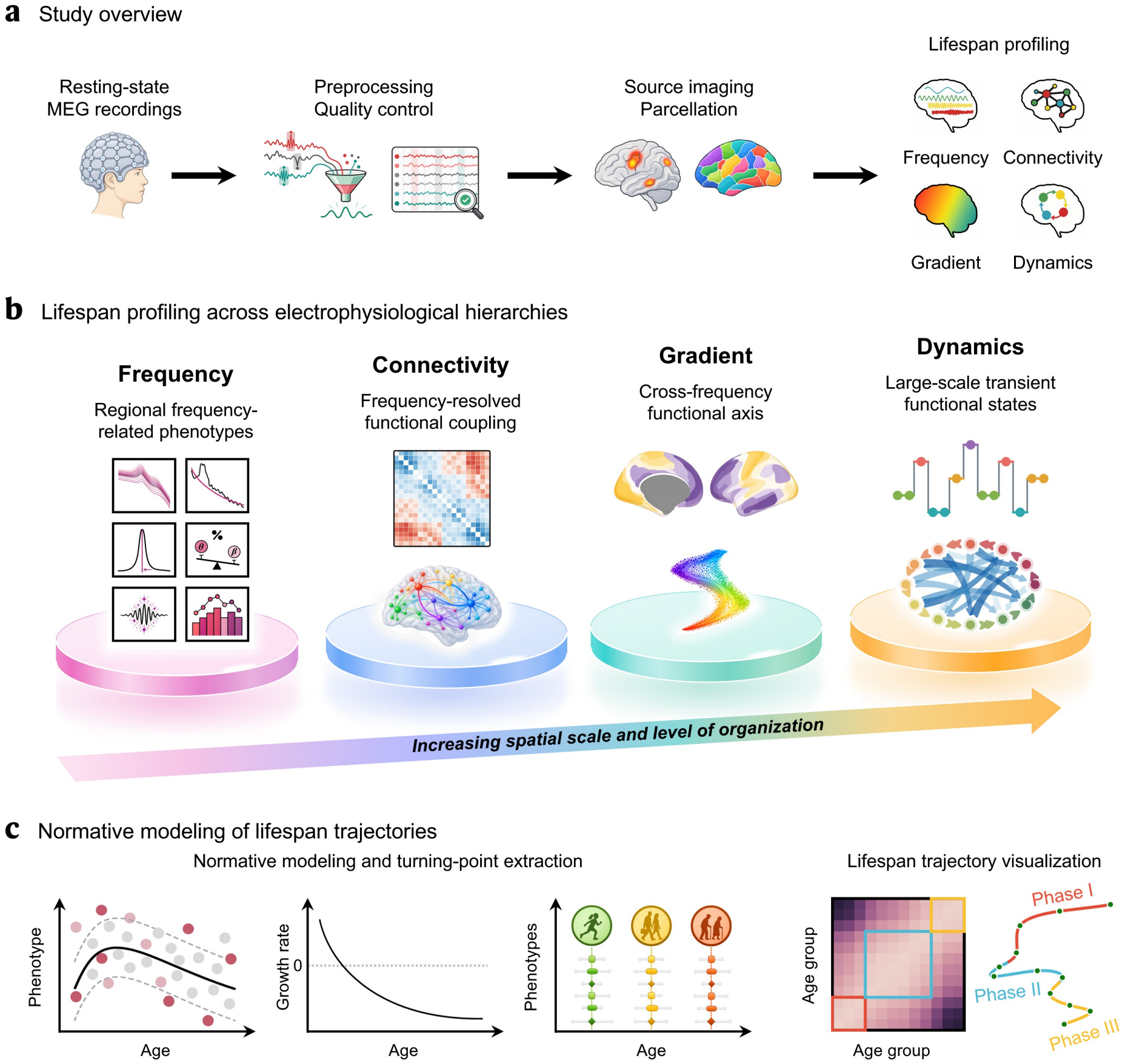
Overview of the lifespan electrophysiological profiling framework. **a, Study overview.** Resting-state MEG recordings underwent standardized preprocessing and manual quality control. Cleaned MEG signals were source-localized and parcellated, followed by comprehensive lifespan profiling. **b, Lifespan profiling across electrophysiological hierarchies**, with increasing spatial scale and level of organization. **c, Normative modeling of lifespan trajectories.** For univariate phenotypes, normative models were fitted across the lifespan, and turning points were identified as zero crossings of the growth-rate curve. For multivariate phenotypes, lifespan trajectories were visualized using multidimensional scaling (MDS), and contiguous lifespan phases were identified using chronology-constrained agglomerative clustering.

**Fig. 2.**
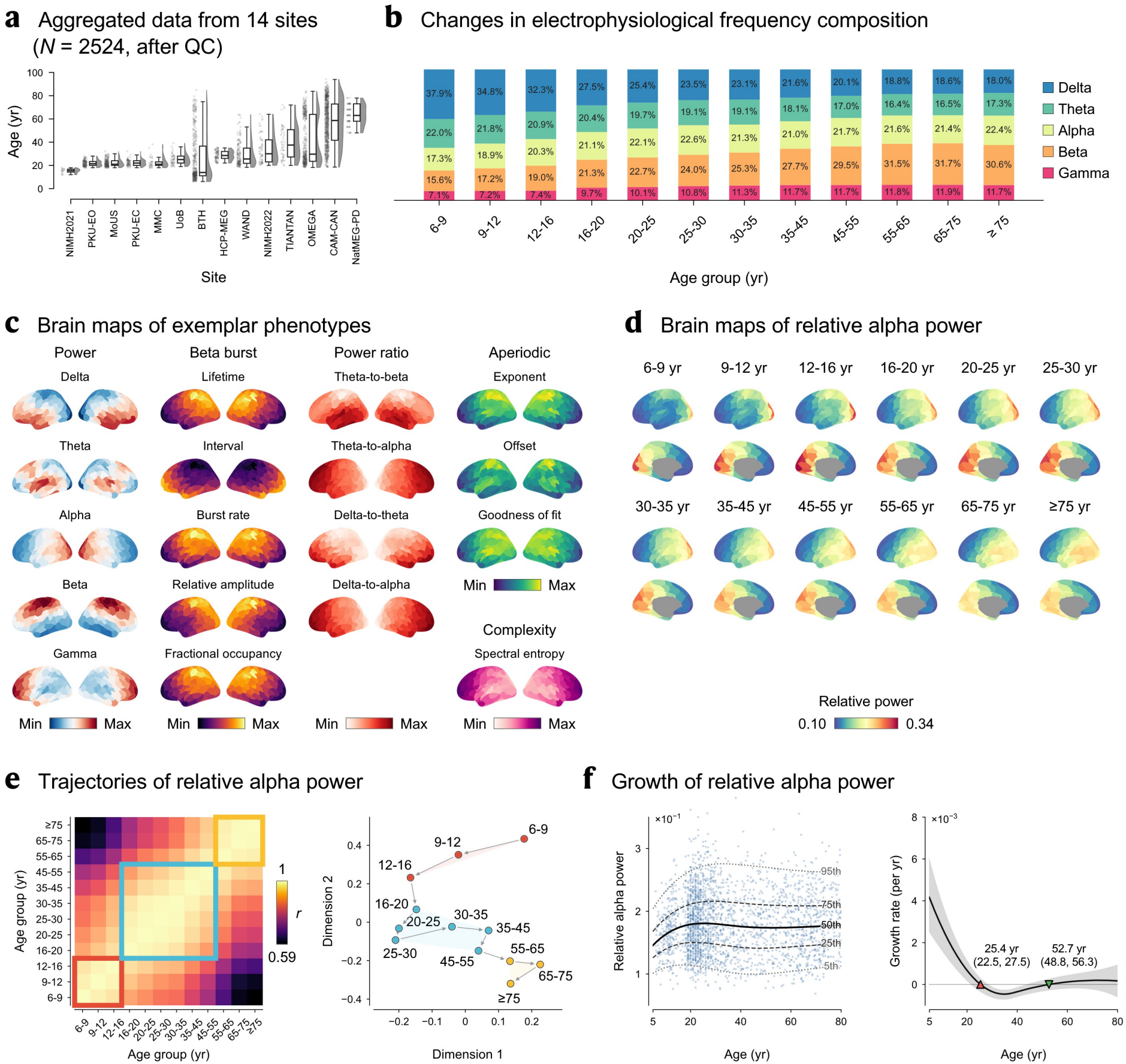
Lifespan organization of regional frequency-related phenotypes. **a, Aggregated data from 14 sites (*N* = 2524, after QC).** Box plots indicate the median and interquartile range (IQR), with whiskers extending to 1.5 × IQR. Dots represent individual participants, and half-violins show age distributions. **b, Changes in electrophysiological frequency composition**, showing the relative contributions of the five canonical frequency bands to their summed power (delta [1–4 Hz], theta [4–8 Hz], alpha [8–12 Hz], beta [15–30 Hz], and gamma [30–49 Hz]). **c, Brain maps of exemplar phenotypes**, averaged across all participants. **d, Brain maps of relative alpha power**, shown as an exemplar spectral phenotype. **e, Trajectories of relative alpha power.** The left panel shows Pearson correlations between the 12 age-group maps, and the right panel shows their MDS embedding. Colors identify chronologically contiguous clusters selected by silhouette score, and arrows follow age. **f, Growth of relative alpha power.** The left panel shows fitted centiles, and the right panel shows the annual growth rate curve. Solid, dashed and dotted curves denote the median, 25th/75th and 5th/95th centiles, respectively. Blue dots show individual data adjusted for fitted site and sex effects. Shading around the growth rate curve and intervals for turning-point ages were estimated from 5,000 bootstrap resamplings. Upward red and downward green triangles identify peaks and troughs, respectively, with 95% bootstrap confidence intervals in parentheses. The horizontal line marks zero growth. Unless stated otherwise, these conventions apply to subsequent trajectory and growth panels. QC, quality control. yr, year.

### Lifespan profiles of regional oscillatory activity

Regional frequency-related phenotypes showed a redistribution of spectral composition across the lifespan (Fig. 2b). As shares of the summed power in the five canonical bands, delta and theta declined from 37.9% and 22.0% in the 6–9-year group to 18.0% and 17.3% in the oldest group (75 years and older). Beta increased from 15.6% in childhood to 31.7% at 65–75 years and then declined to 30.6% in the oldest group. Alpha accounted for 17.3% in childhood, 22.6% at 25–30 years and 22.4% in the oldest group.

We mapped the cortical distributions of oscillatory power, beta-burst properties, power ratios, aperiodic components and spectral entropy (exemplar maps in Fig. 2c; relative power in Fig. 2d and Extended Data Fig. 1a–d). Relative alpha power remained posteriorly weighted across age groups, while its balance across cortical regions changed (Fig. 2d). Chronology-constrained clustering of the 12 age-group maps identified three phases spanning 6–16 years, 16–55 years and 55 years onward (Fig. 2e).

Unless stated otherwise, 95% bootstrap confidence intervals for turning-point ages are given in parentheses. Mean relative alpha power, expressed as a fraction of broadband (1–75 Hz) power, increased from a fitted median of 0.150 at 6 years to a peak of 0.181 at 25.4 years (22.5–27.5), declined to a trough of 0.174 at 52.7 years (48.8–56.3) and then increased slightly (Fig. 2f). After adjustment for the aperiodic background, the alpha-power trajectory retained a similar profile, with a peak at 19.2 years and a trough at 57.0 years (Extended Data Fig. 7). Other bands followed different lifespan patterns (see Supplementary Material). For example, mean relative beta power peaked at 69.4 years (67.2–71.5), whereas gamma power peaked at 47.7 years (44.7–50.2) and reached a trough at 73.6 years (69.8–76.8). Changes in direction were therefore distributed across age in a band-specific manner rather than concentrated at a single transition.

### Lifespan profiles of frequency-resolved functional connectomes

Alpha-band connectomes, estimated from leakage-corrected correlations between oscillatory amplitude envelopes, showed age-dependent changes in interregional organization (Fig. 3a). Within-age-group slopes of regional mean connectivity took both positive and negative values, indicating that cortical regions differed in the timing and direction of connectivity change (Fig. 3b; other bands in Extended Data Fig. 3a–d). Chronology-constrained clustering separated the three youngest age groups (6–16 years) from all later groups (Fig. 3c), whereas the alpha-power maps formed three phases.

**Fig. 3.**
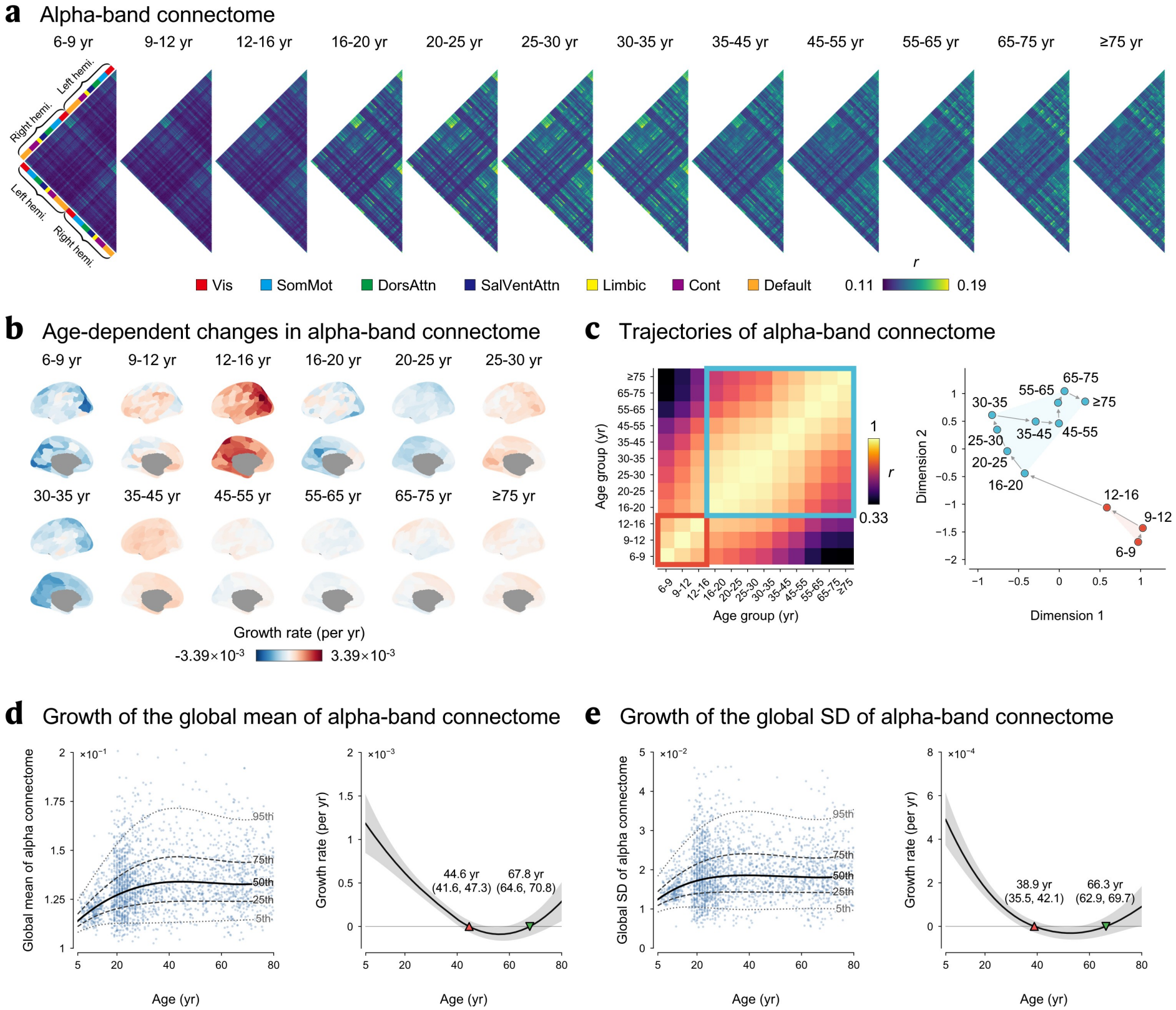
Lifespan organization of frequency-resolved functional connectomes. **a, Alpha-band connectome.** The matrices are age-group averaged. Network margins identify visual, somatomotor, dorsal attention, salience/ventral attention, limbic, control and default mode networks. Unless stated otherwise, these conventions apply to subsequent connectome visualizations. **b, Age-dependent changes in alpha-band connectome.** Red and blue denote positive and negative slopes, respectively. **c, Trajectories of alpha-band connectome. d, Growth of the global mean of alpha-band connectome. e, Growth of the global standard deviation of alpha-band connectome.** hemi., hemisphere. Vis, visual. SomMot, somatomotor. DorsAttn, dorsal attention. SalVentAttn, salience/ventral attention. Cont, control network. SD, standard deviation. yr, year.

Mean alpha connectivity increased from a fitted median of 0.115 at 6 years to a peak of 0.134 at 44.6 years (41.6–47.3), then declined to a shallow trough of 0.133 at 67.8 years (64.6–70.8) before increasing again (Fig. 3d). The dispersion of alpha-connectome values, quantified by their standard deviation, peaked at 38.9 years (35.5–42.1) and reached a trough at 66.3 years (62.9–69.7; Fig. 3e). These later changes were small relative to the increase from childhood to midlife. Mean theta connectivity similarly showed a midlife peak at 45.8 years and a later trough at 61.8 years, whereas mean beta connectivity reached a peak at 55.9 years (Extended Data Fig. 7). Delta-, theta-, beta- and gamma-band connectomes each retained a band-specific spatial organization across age groups (Extended Data Fig. 2a–d).

### Lifespan profiles of cross-frequency functional gradients

Cross-frequency connectomes quantified the similarity of power spectra between cortical regions, and functional gradients summarized the dominant axes of this similarity (Fig. 4a and Extended Data Fig. 4). Here, cross-frequency refers to similarity computed across the spectrum and is distinct from cross-frequency coupling. Values of the sensorimotor–association (S–A) gradient changed with age (Fig. 4b). Clustering of its spatial profiles separated the three youngest age groups from later groups, with continued variation among adult groups (Fig. 4c). Thus, the relative positions of cortical regions along this axis differed most between childhood and later life and continued to shift during adulthood.

**Fig. 4.**
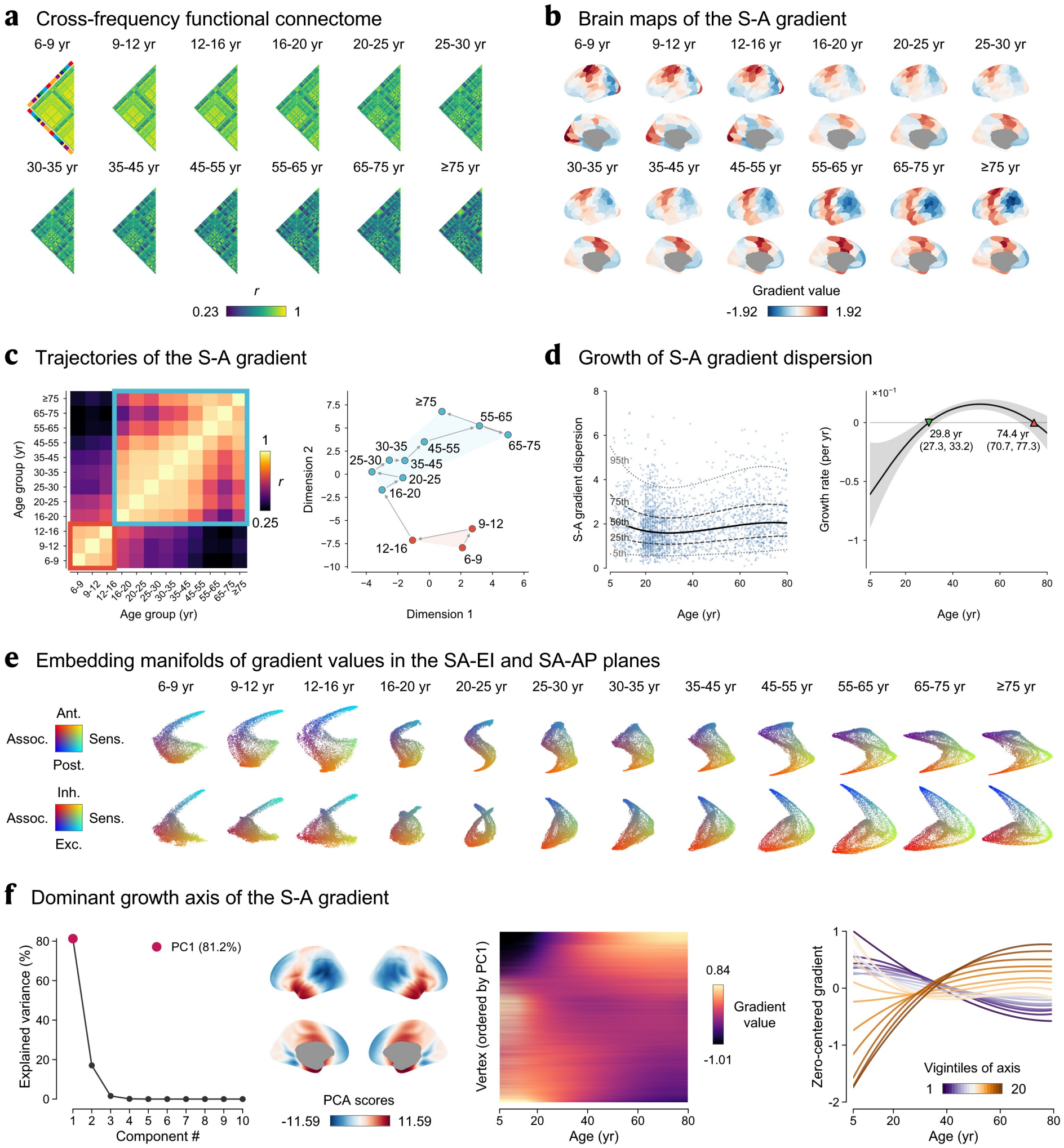
Lifespan organization of cross-frequency functional gradients. **a, Cross-frequency functional connectome. b, Brain maps of the S–A gradient**, showing age-group-averaged S–A patterns. **c, Trajectories of the S–A gradient. d, Growth of S–A gradient dispersion.** Dispersion is the interquartile range of regional gradient values. **e, Embedding manifolds of gradient values in the SA-EI and SA-AP planes.** Vertex colors encode the S–A axis together with the A–P axis (top) or the E–I axis (bottom). **f, Dominant growth axis of the S–A gradient.** PCA identified the first PC as the dominant growth axis, explaining 81.2% of the variance. Panel 1 shows the variance explained by each PC. Panel 2 maps PC1 scores across the cortex. Panel 3 shows mean-centered trajectories ordered by PC1 score. Panel 4 shows zero-centered trajectories averaged within 20 equal-count bins along the axis. PC, principal component. Ant./Post. (A–P), anterior/posterior. Exc./Inh. (E–I), excitatory/inhibitory. Sens./Assoc. (S–A), sensorimotor/association. yr, year.

S–A gradient dispersion, quantified as the interquartile range (IQR) of regional gradient values, decreased from a fitted median of 2.21 at 6 years to a trough of 1.59 at 29.8 years (27.3–33.2), increased to a peak of 2.06 at 74.4 years (70.7–77.3) and then declined slightly (Fig. 4d). Joint embeddings of the S–A axis with the anterior–posterior and excitatory–inhibitory axes were more compact in late adolescence and early adulthood and more extended in younger and older groups (Fig. 4e). Together with the dispersion trajectory, these results suggest reduced regional spectral differentiation toward early adulthood and renewed differentiation in later life, within a spatial pattern that formed a single phase from 16 years onward.

To identify the dominant pattern of age-related change across the cortex, we applied principal component analysis (PCA) to the fitted vertex-wise S–A gradient trajectories. The first component, which we term the dominant growth axis, accounted for 81.2% of the variance (Fig. 4f). Along this axis, trajectories varied continuously from decreases between childhood and later adulthood at the negative pole to increases over the same period at the positive pole. Averaged within 20 equal-count bins along the axis, age-related changes were largest at the two poles and became progressively smaller toward intermediate positions.

### Lifespan profiles of large-scale transient network dynamics

To characterize temporal organization beyond static connectivity, we inferred transient brain states using a canonical 12-state hidden Markov model (HMM) (see Methods; Extended Data Figs. 5 and 6a). As an example, Fig. 5a illustrates a preferred four-state transition motif. The 12 canonical states differed in spectral and network expression. For example, the unimodal visual network (State 3) combined enhanced posterior power with a visual coherence network and an alpha-range spectral peak across age groups (Fig. 5b,c).

**Fig. 5.**
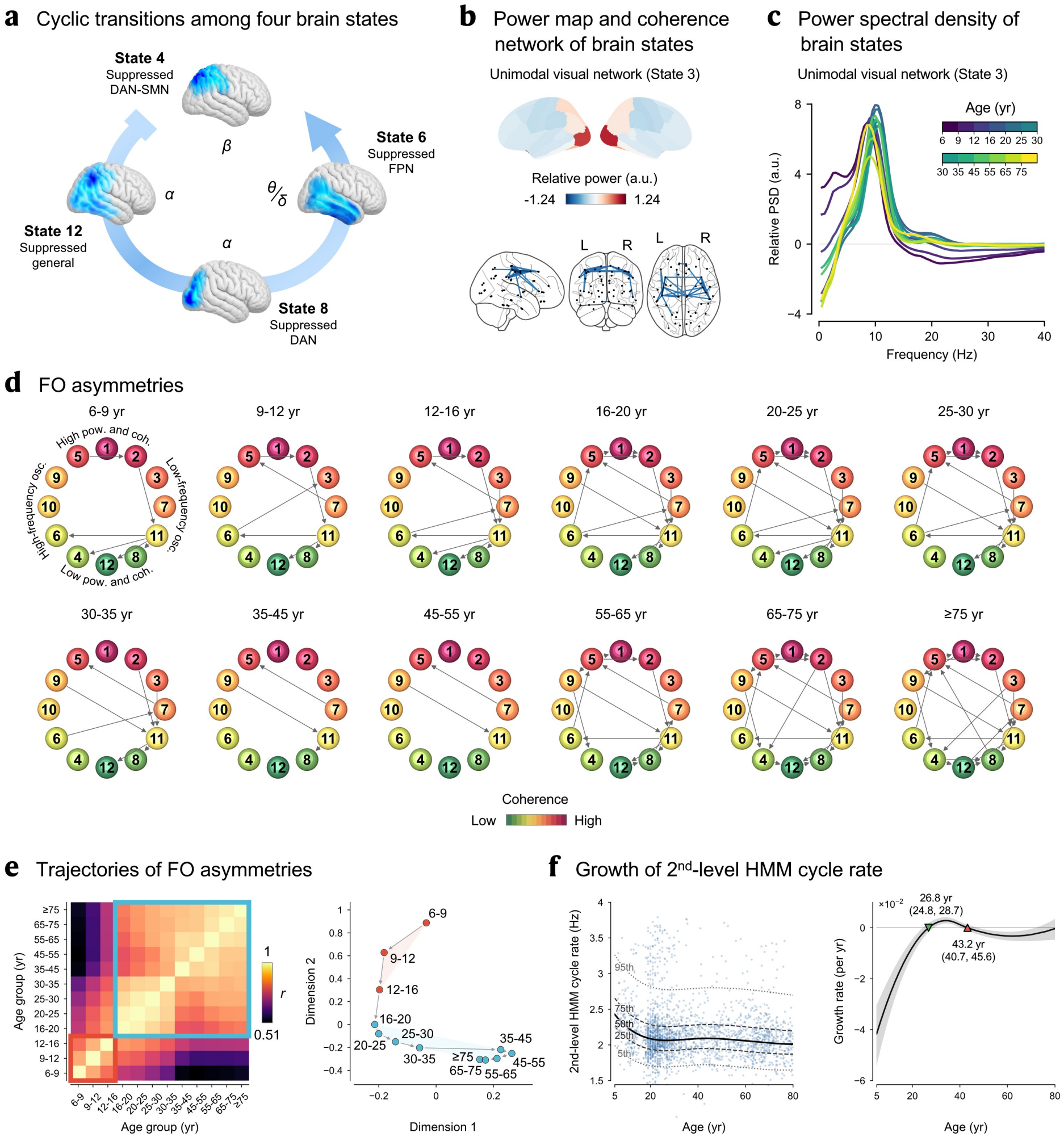
Lifespan organization of large-scale transient network dynamics. **a, Cyclic transitions among four brain states.** The cycle captures a preferred sequence of HMM state transitions shared across age groups. The depicted sequence passes through states 4, 12, 8 and 6 before returning to the initial state. Blue arrows depict transitions. Cortical illustrations show the state power maps, with blue regions marking reduced power relative to the mean across all states, and Greek letters identify their dominant frequency bands. **b, Power map and coherence network of brain states.** Power and coherence are expressed relative to the across-state mean, and the network displays the strongest 2% of absolute edge weights. **c, Power spectral density of brain states.** The spectra show the same state relative to the across-state mean. Colors encode age. In **b** and **c**, the unimodal visual network is shown as an example. **d, FO asymmetries.** The diagrams show FO differences between successive halves of intervals separating visits to a reference state. Arrows indicate stronger forward than reverse ordering (one-sided paired *t*-tests with Bonferroni correction across 132 ordered state pairs within each age group; familywise *P* < 0.05 and Cohen’s *d* ≥ 0.8). Nodes are colored by coherence rank. **e, Trajectories of FO asymmetries. f, Growth of 2nd-level HMM cycle rate.** DAN, dorsal attention network. SMN, somatomotor network. FPN, frontoparietal network. FO, fractional occupancy. HMM, hidden Markov model. a.u., arbitrary units. L/R, left/right. pow., power. coh., coherence. osc., oscillations. yr, year.

Fractional-occupancy (FO) asymmetries, derived from temporal-interval network density analysis (TINDA; van Es et al., 2025), quantified whether one state tended to precede or follow another. Age-group asymmetry matrices and cycle diagrams showed age-related changes in this ordering (Fig. 5d and Extended Data Fig. 6b). Arrows mark state pairs whose directional asymmetry survived Bonferroni correction (*P* < 0.05) with an effect size of at least 0.8 (Cohen’s *d*). Chronology-constrained clustering of FO-asymmetry profiles separated the three youngest groups from later groups (Fig. 5e). Strong directional preferences became less widespread toward midlife, involved the fewest state pairs at 35–55 years and became more widespread again in later life (Fig. 5d).

A second-level HMM with four meta-states summarized patterns of occupancy across the 12 canonical states within short temporal windows, allowing us to estimate the rate at which these patterns recur (Extended Data Fig. 5). This cycle rate decreased from a fitted median of 2.39 Hz at 6 years to 2.06 Hz at a trough at 26.8 years (24.8–28.7), increased slightly to a peak of 2.09 Hz at 43.2 years (40.7–45.6) and then declined again (Fig. 5f). Cycle rates were therefore relatively lower in early adulthood than in childhood and declined again after midlife, separated by a modest midlife increase.

### Shared transitions and lifespan stages of spectral and connectivity change

Across the four hierarchies, 151 of the 192 phenotypes showed at least one turning point and 56 showed more than one, yielding 213 turning points between 11.7 and 74.9 years (Extended Data Fig. 7). We next asked whether spectral and connectivity phenotypes shared transitions in their age-related change. Specifically, we analyzed 25 cortex-averaged phenotypes, comprising the amplitude-envelope correlation, aperiodic-adjusted relative power, peak frequency and peak power in each of the five canonical bands (20 in total), the cross-frequency spectral similarity, two aperiodic components (exponent and offset) and two beta-burst summaries (temporal component and amplitude). We restricted this analysis to spectral and connectivity phenotypes and excluded functional gradient and HMM phenotypes as they were derived from higher-order embeddings and state models.

After adjusting for sex and site, we fitted joint age curves that could change slope at shared ages across 25 spectral and connectivity phenotypes. To assess the robustness of transition-count selection, we fitted candidate models in 5,000 site-stratified participant bootstrap resamplings and selected *K* by minimum Bayesian information criterion (BIC) within each resample. Three transitions were selected most frequently (57.8% of resamples), and we therefore adopted the resulting four-stage model as the primary description (Extended Data Fig. 9c). We then fitted the selected three-transition model to all 2,524 participants to estimate the transition ages.

The three transitions occurred at 11.9 years (11.1–13.5), 20.6 years (19.7–22.3) and 55.1 years (46.2–58.1), delimiting stages that span childhood to early adolescence (Stage 1), adolescence to early adulthood (Stage 2), early adulthood to midlife (Stage 3) and midlife to older adulthood (Stage 4; Fig. 6a). The first two transitions were localized more precisely than the third. Because few sites contributed at the extremes of the age range (Extended Data Fig. 8i), candidate transition ages were constrained to 10–75 years. Within each stage, least absolute shrinkage and selection operator (LASSO; Tibshirani, 1996) regression identified phenotypes that predicted age conditional on the others, and univariate correlations quantified the direction and strength of each phenotype’s age association (Fig. 6b).

**Fig. 6.**
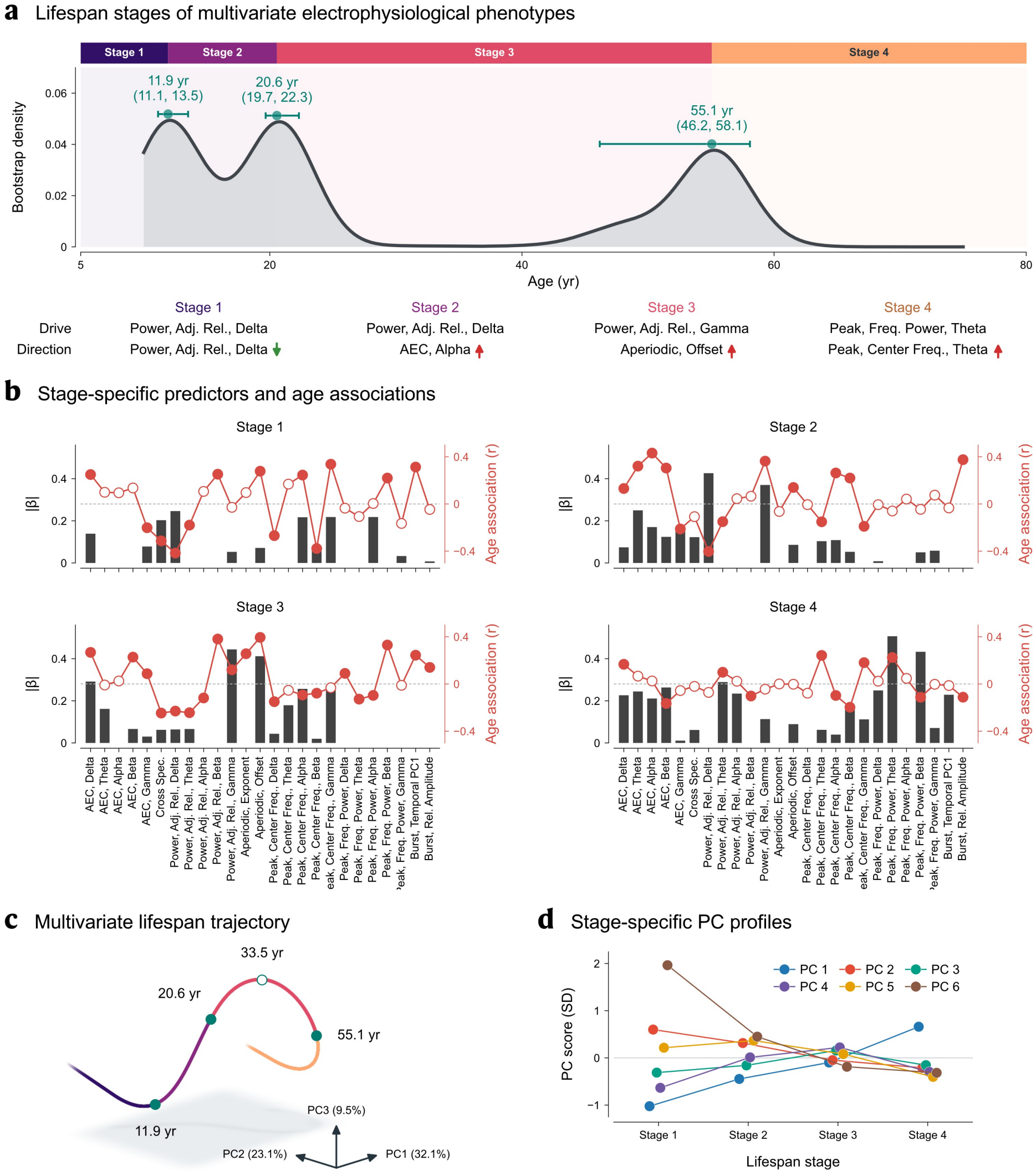
Lifespan organization of multivariate electrophysiological phenotypes. **a, Lifespan stages of multivariate electrophysiological phenotypes.** Age-related changes in 25 harmonized frequency and connectivity phenotypes were modeled jointly in 2,524 healthy participants, identifying three shared transitions. The gray curve shows the distribution of transition ages across 5,000 site-stratified bootstrap resamplings. Green dots mark the estimated transitions, and horizontal bars show their 95% CIs conditional on *K* = 3. For each stage, “Drive” identifies the phenotype with the largest absolute coefficient in the age-prediction model, and “Direction” identifies the phenotype most strongly correlated with age. Upward red and downward green arrows indicate positive and negative correlations, respectively. **b, Stage-specific predictors and age associations.** Bars show the magnitude of each phenotype’s standardized coefficient in a LASSO model predicting age within each stage. Red points show Pearson correlations between each phenotype and age. Filled points indicate significant correlations after Benjamini–Hochberg correction across all 100 stage–phenotype comparisons (two-sided, adjusted *P* < 0.05), and open points indicate adjusted *P* ≥ 0.05. **c, Multivariate lifespan trajectory.** The curve illustrates how multivariate electrophysiological phenotypes change with age in the space of the first three PCs, which explain 32.1%, 23.1% and 9.5% of the variance, respectively. Colors identify the four stages, and filled dots mark the transitions. The open dot at 33.5 years marks a local peak in PC3. Component scores are expressed in standard deviations of participants’ scores. **d, Stage-specific PC profiles.** Each colored line shows the mean score of one of the six retained PCs across the four stages, expressed in standard deviations of participants’ scores. The profiles summarize how different combinations of electrophysiological phenotypes characterize each stage. AEC, amplitude-envelope correlation. Adj., aperiodic-adjusted. Rel., relative. Freq., frequency. Cross Spec., cross-frequency spectral correlation. PC, principal component. SD, standard deviation. yr, year.

Fig. 6a summarizes the strongest predictor and individual age association in each stage. In Stage 1 (*n* = 154 participants), aperiodic-adjusted relative delta power was both the strongest predictor of age and the phenotype most strongly associated with age, decreasing over this period (*r* = −0.42, Benjamini–Hochberg [BH]-adjusted *P* = 3.92 × 10^−7^). In Stage 2 (*n* = 359), adjusted delta power remained the strongest predictor, whereas mean alpha-band connectivity showed the strongest age association and increased (*r* = 0.43, BH-adjusted *P* = 1.17 × 10^−16^). In Stage 3 (*n* = 1,332), adjusted gamma power became the strongest predictor, and the aperiodic offset showed the strongest age association, increasing over this period (*r* = 0.39, BH-adjusted *P* = 7.20 × 10^−49^). In Stage 4 (*n* = 679), theta peak power became the strongest predictor, and theta peak frequency showed the strongest age association, increasing with age (*r* = 0.24, BH-adjusted *P* = 1.10 × 10^−9^). Here, the strongest predictor identifies the leading contributor to the statistical model rather than a unique or causal driver of aging. Nested five-fold cross-validation yielded out-of-fold *R*^2^ values of 0.37, 0.57, 0.42 and 0.26 for Stages 1–4, respectively, with mean absolute errors of 1.12, 1.47, 5.80 and 5.89 years. These estimates apply to harmonized, sex-adjusted data within the selected stages, and absolute errors scale with the age span of each stage.

We then applied PCA to summarize how these spectral and connectivity phenotypes covaried. Parallel analysis supported six principal components (PCs), which together explained 82.5% of the variance (Extended Data Fig. 9b, top panel), with the first three explaining 32.1%, 23.1% and 9.5%, respectively. Feature–PC correlations (Extended Data Fig. 9a) indicated that PC1 captured aperiodic and beta-burst variation, with higher scores reflecting larger aperiodic exponents and offsets and higher burst temporal-component scores. Its mean standardized score increased across stages, from −1.02 SD in Stage 1 to 0.66 SD in Stage 4 (Fig. 6d). PC2 contrasted theta and alpha power with delta peak power and aperiodic-adjusted beta and gamma relative power. Its mean score decreased across the four stages, although its continuous age profile rebounded in later life. PC3 captured connectivity and burst amplitude, correlating positively with theta- to gamma-band amplitude-envelope correlations and relative beta-burst amplitude, and its age profile rose from adolescence to a maximum in the early-to-mid thirties before declining. These complementary profiles produce the curved multivariate trajectory in Fig. 6c. PC4 contrasted alpha with theta phenotypes (adjusted power and peak power), peaked in the mid-twenties and had the highest mean score of the six components in Stage 3 (Fig. 6d; Extended Data Fig. 9b, bottom panel). Those stage transitions therefore summarize shifts in the combined electrophysiological profile, whereas individual phenotypes peak or reverse direction at their own ages.

### Reproducibility and robustness of trajectories, turning points and lifespan stages

We assessed whether phenotype trajectories and turning points were reproducible across participant samples and robust to differences between recording sites. Age curves estimated separately in two halves of the sample showed high split-half reproducibility (Extended Data Fig. 8a). The median Lin’s concordance correlation coefficient (CCC; Lin, 1989) was 0.94. The median absolute age difference between halves was 2.57 years, and turning-point ages were highly correlated (Spearman’s *ρ* = 0.97, *P* < 0.001; Extended Data Fig. 8b).

We next removed each site in turn and refitted the models to test whether the lifespan profiles depended on any single cohort. Across phenotypes, the 95th percentile of normalized root-mean-square error (RMSE) across the 14 LOSO folds had a median of 0.075 (IQR, 0.058–0.089; Extended Data Fig. 8c). RMSE was normalized by the corresponding full-sample phenotype standard deviation. Of the 213 full-sample turning points, 188 (88.3%) were recovered in at least 90% of site-omission refits (median recovery rate, 92.9%; IQR, 92.9–100%; Extended Data Fig. 8d). Trajectory errors were smaller when the remaining participants retained more of the original age coverage (Spearman’s *ρ* = −0.61, *P* = 0.021; Extended Data Fig. 8h).

Site harmonization reduced site-related variance while preserving age-related variance. After harmonization, the phenotypes provided less information about which site a participant came from, as shown by reduced site-prediction accuracy (median change in balanced accuracy, −0.050; Extended Data Fig. 8e). The proportion of phenotype variance explained by site decreased (median change in partial *R*^2^, −0.062; Extended Data Fig. 8f). By contrast, the proportion explained by age remained almost unchanged (median change in partial *R*^2^ below 0.001; Extended Data Fig. 8g).

The sites nevertheless sampled different age distributions, with fewer contributing sites at the youngest and oldest ages (bias-corrected Cramer’s *V* = 0.31, permutation *P* < 0.001; Extended Data Fig. 8i). We therefore repeated the trajectory analysis after balancing site contributions within age ranges represented by multiple sites. For the mean aperiodic exponent, shown as an exemplar phenotype, the site-balanced curve closely followed the full-sample curve and preserved its principal age-related changes (Extended Data Fig. 8j). Across all four hierarchies, full-sample and site-balanced trajectories agreed closely for most phenotypes (Extended Data Fig. 8k).

To quantify model-selection uncertainty, we examined the BIC-selected transition count and transition ages across 5,000 site-stratified participant bootstrap resamples. Three transitions were selected in 57.8% of resamples, followed by two transitions in 39.2% and four transitions in 3.0% (Extended Data Fig. 9c). This modal selection supports three transitions as the primary model over the other two models. When the number of transitions and timing were allowed to vary across resamples, transitions within five years of 11.9, 20.6 and 55.1 years were recovered in 60.3%, 100% and 80.4% of resamples, respectively. The transition near 20.6 years was the most consistently recovered, whereas the early-life and midlife transitions exhibited greater resampling variability.

## DISCUSSION

We mapped cortical electrophysiology at four complementary levels in 2,524 participants aged 6–94 years. Local rhythms, frequency-specific connectivity, cortical spectral gradients and transient network dynamics followed distinct age schedules, with changes continuing throughout adulthood. Joint modeling of spectral and connectivity phenotypes identified broader transitions near 12, 21 and 55 years. Together, these findings suggest that lifespan reorganization involves changing relationships among electrophysiological processes rather than a single timetable of maturation and decline. Cross-species profiling under anesthesia similarly links shorter local timescales to reduced interregional synchrony (Luppi et al., 2026). By placing these processes within a common age reference, this study complements anatomical and hemodynamic brain charts with directly measured neuronal activity.

The separation between the alpha-power and alpha-connectivity peaks illustrates this point. Relative alpha power peaked near 25 years, whereas alpha connectivity peaked near 45 years, suggesting that stronger distributed coordination can coexist with lower relative local rhythmic expression. Adult MEG data similarly show that frequency-specific phase-connectivity trajectories differ from concurrent changes in oscillatory power (Ruuskanen et al., 2026). Although the connectivity metrics differ, both studies indicate that power alone incompletely characterizes network reorganization. The temporal separation persisted after alpha power was adjusted for the aperiodic background, although the adjusted peak shifted earlier, to 19.2 years. Separating periodic and aperiodic components therefore changes the timing attributed to local oscillations while preserving their distinction from network coupling (Donoghue et al., 2020). Because envelope correlation quantifies statistical covariation rather than directed information transfer, the later peak concerns coordinated amplitude fluctuations between regions. Considering power and connectivity together therefore provides a fuller picture of network maturation.

Protracted development of the anatomical substrates supporting distributed interactions offers one possible explanation for this separation. Alpha activity involves cortical and thalamocortical generators and propagation between cortical territories (Halgren et al., 2019). Cortical myeloarchitecture relates to electrophysiological network organization, and myelin-sensitive MRI shows regionally staggered maturation extending into midlife (Hunt et al., 2016; Grydeland et al., 2019). Continued refinement of these substrates could therefore support changes in interregional coordination after local relative power has peaked. More generally, overlapping changes in rhythm-generating circuits, network inputs and spectral decomposition could produce successive reversals within a phenotype. These mechanisms remain hypotheses because tissue properties and synaptic processes were not measured here.

Cross-frequency gradients reveal how the reorganization is distributed along the cortical hierarchy. The S–A gradient contracted toward early adulthood and expanded in later life, indicating changes in regional spectral differentiation within a spatial pattern that was relatively stable across adulthood. Developmental fMRI also places asynchronous cortical refinement along the S–A axis (Sydnor et al., 2023). However, fMRI studies report developmental expansion followed by later contraction of S–A gradient range, the opposite of the spectral trajectory observed here (Taylor et al., 2026; Li et al., 2026). Our gradients summarize similarities between regional spectra, whereas fMRI gradients summarize hemodynamic connectivity profiles, so expansion of the spectral gradient indicates greater regional spectral differentiation, a property distinct from the segregation of functional networks. The contrasting trajectories suggest that spectral identity and hemodynamic network organization follow different age-related courses along the S–A axis. A recent adult MEG study adds a directional perspective, reporting weaker sensory-to-association propagation of slow activity and stronger reverse beta propagation with age (X. Liu et al., 2026). Regional microarchitecture and transcriptomic specialization offer plausible substrates for spectral differentiation (Burt et al., 2018; Shafiei et al., 2023), consistent with frequency- and network-specific changes in coupling between cortical thickness and oscillatory power (Picci et al., 2026).

Transient network dynamics suggest that development and aging alter both the pace and the ordering of recurrent brain activity. The cycle rate derived from the second-level HMM modeling declined toward early adulthood, increased slightly in midlife and then decreased, whereas strong pairwise temporal asymmetries became less widespread toward midlife and more widespread again in older age. These profiles separate how often network configurations recur from how consistently states occupy preferred temporal positions relative to one another. Hierarchical accounts of brain dynamics similarly distinguish individual state visits from the temporal structure that links them over longer intervals (Vidaurre et al., 2017; van Es et al., 2025). In later life, declining cycle rates coexisted with strong temporal asymmetries in more state pairs, suggesting that slower recurrence can accompany more widespread directional preferences in state ordering.

The shared transitions capture a different aspect of lifespan organization. Peaks and troughs mark reversals in individual phenotypes, whereas shared transitions mark shifts in the combined age associations of spectral and connectivity phenotypes. The two need not coincide, because a shared transition can occur while individual phenotypes continue to increase or decrease. Structural-connectome studies likewise identify multiple lifespan epochs, with boundaries that differ from those estimated here (Mousley et al., 2025). Such differences are expected when modalities and models capture different properties of brain organization. The four-stage description is therefore best interpreted as a summary of continuous electrophysiological variation.

The early transitions can be situated within established accounts of cortical development. In Stages 1 and 2, aperiodic-adjusted relative delta and theta power were negatively associated with age, whereas mean alpha-band connectivity was positively associated with age in Stage 2. Longitudinal MRI shows earlier maturation of sensorimotor cortex and more protracted development of association regions (Gogtay et al., 2004). During adolescence, cortical consolidation concentrates in association hubs, and structure–function coupling strengthens in selected transmodal regions (Whitaker et al., 2016; Baum et al., 2020). These processes offer a possible anatomical context for the changing balance between local spectral reconfiguration and interregional coordination in the early stages.

Adult and later-life profiles argue against treating adulthood as a physiologically stable interval. In Stage 3, the prominence of gamma power and the aperiodic offset indicates continuing changes in local rhythms and broadband spectral composition. Gamma generation depends on interactions between excitatory populations and inhibitory interneurons, which provides a circuit-level context for these associations (Sohal et al., 2009), although gamma power alone cannot establish how those interactions change with age. Aperiodic activity captures an additional dimension of neuronal population dynamics that also changes with age (Voytek et al., 2015). After midlife, theta peak power was the strongest predictor of age conditional on the other phenotypes, whereas theta peak frequency showed the strongest univariate age association. These associations occurred against a background of white-matter microstructural change and reduced segregation of association systems (Sexton et al., 2014; Chan et al., 2014). These relationships motivate mechanistic studies that distinguish statistical age predictors from biological drivers of aging.

Several limitations should be acknowledged. First, our cross-sectional trajectories describe population-level age associations rather than developmental transitions within individuals. Longitudinal follow-up is needed to separate age-related change from cohort differences and to determine whether the estimated turning points correspond to within-person change (Di Biase et al., 2023). Age and acquisition site were partly confounded, because few sites contributed participants at the youngest and oldest ages (Extended Data Fig. 8i), and sites also differed in MEG system and resting-state protocol. Harmonization and site-balanced resampling preserved the principal trajectories, but independent pediatric and older-age cohorts are needed to confirm the earliest and latest turning points. A recent study using optically pumped magnetometer MEG documented age-related changes in oscillatory activity in children aged 1–5 years (Rhodes et al., 2026), underscoring the need to extend these maps into early childhood. Second, our sample remains modest relative to existing MRI lifespan initiatives that include approximately 30,000–100,000 participants (Bethlehem et al., 2022; Sun et al., 2025), underscoring the need for larger MEG cohorts and independent replication (da Silva Castanheira et al., 2025). Precise estimation of extreme centiles requires large samples and is particularly uncertain near the limits of the sampled age range (Bozek et al., 2023). Third, restricting the sample to healthy participants limits generalization to atypical development and pathological aging. Extending these analyses to neurological and psychiatric populations would help determine whether disease-related alterations reflect shifts in the timing or shape of typical trajectories, or distinct electrophysiological patterns.

The biological nature of these trajectories also remains to be established. Comprehensive, age-appropriate cognitive assessments spanning memory, attention, executive function and language are needed to test whether electrophysiological turning points accompany changes in cognitive performance. Comparisons with MRI require caution because the modalities capture different aspects of brain organization. Electromagnetic and hemodynamic networks show regionally varying correspondence (Shafiei et al., 2022), and vascular contributions can influence fMRI age effects (Tsvetanov et al., 2015). Progress toward personalized neuroscience will require repeated measurements, reproducible phenotypes and externally validated normative models to quantify individual deviations and test their cognitive and clinical relevance.

## METHODS

### Datasets and participants

We assembled a cross-sectional reference sample of 2,524 participants aged 6–94 years (1,325 female) from 16 studies across 14 acquisition sites, all classified as healthy controls in the corresponding datasets. For each participant, we recorded age, sex, and the availability of an original structural MRI. Dataset access information is provided in Data Availability.

### Ethics Approval and Informed Consent

Each contributing study was approved by its local institutional review board or research ethics committee and obtained written informed consent from adult participants, with parental permission and participant assent for minors as applicable. We performed a secondary analysis of de-identified data under the corresponding data-use agreements. Dataset-specific approvals and consent procedures are reported in the original cohort publications.

### MEG and MRI data preprocessing

Resting-state MEG recordings were acquired under the protocols of the contributing studies using Elekta/MEGIN, CTF and 4D/BTi MEG systems. The Peking University eyes-closed (PKU-EC) and eyes-open (PKU-EO) datasets were acquired at the Center for MRI Research, Peking University, Beijing, China (Shu et al., 2020; Lyu et al., 2025; Xu et al., 2025; L. Liu et al., 2026; Wang et al., 2026). All recordings were processed with a shared preprocessing workflow with system-specific environmental-noise suppression (Taulu et al., 2004). Recordings requiring Maxwell filtering were processed with temporal signal-space separation using 10-s windows (Taulu and Simola, 2006). We applied third-order gradient compensation to CTF recordings without prior compensation and additionally applied Maxwell filtering to Open MEG Archive (OMEGA) recordings to reduce noise (as recommended by the data curators). We suppressed power-line interference at the local mains frequency (50 or 60 Hz) and its first harmonic, with an additional 88-Hz notch for the Cambridge Centre for Ageing and Neuroscience (Cam-CAN) dataset, then band-pass filtered the signals at 1–100 Hz and resampled them to 250 Hz.

Bad channels and segments were annotated manually by two raters (the first and second authors, W. X. and P. L.), each with more than six years of experience in MEG data processing, using a common set of quality-control criteria across datasets. Ambiguous cases and disagreements were resolved by consensus with a third rater (B. L.). We fitted independent component analysis to the retained MEG channels, selecting components to explain 99.99% of the variance, up to a maximum of 80 components (Hyvärinen, 1999). Cardiac, ocular and muscle components were identified using available physiological channels and automated classification from a modified version of MNE-ICALabel, followed by manual review of component properties and time courses (Treacher et al., 2021; Li et al., 2022). Selected artifact components were removed. Before source-level epoching, epochs overlapping the bad-segment annotations were excluded.

When an original structural MRI was unavailable (missing or insufficient image quality for 223 participants; 8.8% of the whole sample), an individualized pseudo-MRI was generated by warping a template MRI and its anatomical surfaces to the digitized head shape using the Pseudo-MRI Engine (Jaiswal et al., 2025). Each participant’s T1-weighted MRI was segmented and labeled with FreeSurfer (Fischl, 2012) using the *recon-all* command. When available, the individual MEG–MRI coregistrations provided by the source datasets were used to place the sensor geometry and anatomical models in a common coordinate system (Dale et al., 1999). Otherwise, an automatic coregistration procedure in MNE-Python was performed, with manual adjustment when automatic coregistration failed or insufficient digitized head-shape points were available (Gramfort et al., 2014). All coregistrations were visually inspected to assess the alignment of the head shape and fiducial points with the anatomical surfaces.

### Source reconstruction and parcellation

Forward models were computed from each participant’s anatomical model and MEG–MRI transformation. We reconstructed cortical activity using a scalar linearly constrained minimum variance beamformer (van Veen et al., 1997). The empirical data covariance was regularized by 5% to improve the numerical stability of its inversion. An *ad hoc* noise covariance, constructed from the mean sensor variance within each available MEG channel type, scaled the contributions of magnetometers and gradiometers. Source orientation was chosen to maximize power before weight normalization, and spatial filters used rotation-invariant unit-noise-gain normalization (Sekihara et al., 2004).

For regional spectral phenotypes, frequency-resolved functional connectomes and parcel-level functional gradients, we divided the cleaned MEG data into 6-s epochs with 3-s overlap and used the 200-parcel, seven-network Schaefer cortical atlas (Yeo et al., 2011; Schaefer et al., 2018). The 6-s epoch duration was sufficient for resting-state MEG spectral estimation and identical to that used in previous literature (Wiesman et al., 2022). We extracted regional time courses using an orientation-aware procedure that accounted for source polarity. For vertex-level gradient analyses and HMM analyses, signals were additionally low-pass filtered at 45 Hz. Vertex-level source estimates were morphed to fsaverage (Fischl et al., 1999). HMM analysis used a 54-region Desikan–Killiany parcellation to match the pretrained canonical HMM (Desikan et al., 2006).

### Regional electrophysiological phenotypes

We characterized regional spectral composition and temporal activity using periodic and aperiodic spectral features, power ratios, beta bursts and spectral entropy. Features were estimated within epochs and averaged for each participant and each parcel. For a given phenotype, the whole-brain mean was weighted by the number of cortical vertices in each parcel, and spatial dispersion was characterized by the between-parcel standard deviation and IQR. These three summaries yielded 117 scalar frequency-related phenotypes.

Power spectral densities (PSDs) were estimated with Welch’s method using 2-s windows, 50% overlap and zero-padding to a 0.05-Hz frequency grid. Spectra over 1–75 Hz were parameterized as an aperiodic background with a knee and superimposed periodic peaks (Donoghue et al., 2020). Peak widths were limited to 1–12 Hz, and the relative peak threshold was two standard deviations above the flattened spectrum. We retained the aperiodic offset and exponent, the model goodness of fit and, for the strongest fitted peak within each canonical band, its center frequency, power above the aperiodic component and bandwidth.

Canonical bands were delta, 1–4 Hz; theta, 4–8 Hz; alpha, 8–12 Hz; beta, 15–30 Hz; and gamma, 30–49 Hz. Relative power was integrated band power divided by total power over 1–75 Hz. Aperiodic-adjusted relative power used the residual linear-power spectrum after subtracting the fitted aperiodic component, with total residual power over 1–75 Hz as the denominator. Theta-to-beta, theta-to-alpha, delta-to-theta and delta-to-alpha ratios were the base-10 logarithm of the corresponding integrated band-power ratios. Beta bursts were detected in the Hilbert-amplitude envelope of a standardized 15–30-Hz time course. A burst comprised consecutive samples at or above the epoch-specific 75th envelope percentile for at least one 15-Hz cycle. We measured mean burst lifetime, burst interval, count, rate, fractional occupancy and mean peak envelope amplitude. Burst rate was calculated as the number of bursts divided by epoch duration; occupancy was the fraction of burst samples, and intervals extended from one burst end to the next burst onset (Tinkhauser et al., 2017). Spectral complexity was quantified as the Shannon entropy of the PSD.

### Frequency-resolved connectomes and cross-frequency gradients

Within each canonical band, we calculated pairwise, leakage-corrected amplitude-envelope correlation (AEC; Brookes et al., 2012; Brookes et al., 2016). For each pair of brain regions, we regressed one band-filtered time course on the other without an intercept and took the amplitude of the temporally centered Hilbert analytic signal. We defined the within-epoch connection weight as the mean absolute correlation across the two orthogonalization directions in equation (1):

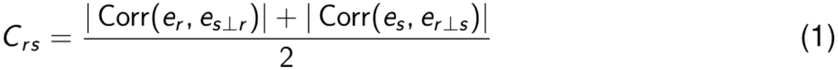

where *C_rs_* denotes the within-epoch connection weight between regions *r* and *s*, and Corr denotes the Pearson correlation coefficient. The envelopes *e_r_* and *e_s_* are the amplitudes of the analytic signals from the regions *r* and *s*, respectively; *e_s_*_⊥_*_r_* (*e_r_*_⊥_*_s_*) is the corresponding envelope after orthogonalizing the signal from region *s* (*r*) with respect to that from region *r* (*s*). Absolute values are taken before averaging the two directional correlations.

We averaged these connection weights across epochs and excluded self-connections. Each frequency-resolved connectome was summarized by the mean, standard deviation and IQR of off-diagonal values. Regional mean connectivity averaged a parcel’s connections to all other parcels. Age-group connectomes are shown for alpha in Fig. 3a and for the other bands in Extended Data Fig. 2a–d. To map regional age-dependent changes, we fitted ordinary least-squares regressions of harmonized regional mean connectivity on age separately within each age group. The fitted age coefficients were mapped across parcels (Fig. 3b and Extended Data Fig. 3a–d).

The cross-frequency functional connectome described the similarity of spectral composition between parcels. We averaged epoch PSDs, retained frequencies from 1 Hz to below 45 Hz, sparsified each spectrum to its strongest 10% of frequency samples and calculated Pearson correlations between spectra. For gradient-reference construction, participant affinities were Fisher-transformed and averaged within age groups with Gaussian weights centered on the group’s mean age and a bandwidth equal to its age standard deviation, then inverse-transformed.

We applied diffusion-map embedding to cosine similarity between cortical affinity profiles, retaining four components (Coifman and Lafon, 2006; Vos de Wael et al., 2020). Age-group embeddings were aligned by Procrustes analysis using the 20–25-year group as the initial reference and restored to chronological order. Individual parcel-level and vertex-level embeddings were aligned to their age-group references with centering and scaling. The fourth component represented the S–A axis used in the main figures (Extended Data Fig. 4). For the dominant axis in Fig. 4f, we fitted a cubic age polynomial to each vertex’s S–A gradient values. PCA, with vertices as observations and ages as variables, identified the dominant growth axis. For the purpose of visualization, trajectories were centered within vertices, ordered by first-component scores and averaged within 20 equal-count bins along that axis.

### Transient brain states and higher-order dynamics

A canonical 12-state HMM pretrained on the Cam-CAN dataset provided common transient-state definitions (Gohil et al., 2026; Extended Data Figs. 5 and 6a). Regional time courses were symmetrically orthogonalized to reduce source leakage (Colclough et al., 2015), aligned to the canonical channel-sign covariance template, time-delay embedded with 15 samples per parcel, projected onto the canonical 120-component PCA basis and standardized. We inferred state probabilities from the pretrained means, covariances, transition probabilities and initial-state probabilities without fitting the first-level model to this cohort. Each sample was assigned to its highest-probability state. Unembedded time courses were trimmed to match the retained state-inference samples.

State-specific PSD and coherence spectra were estimated with multitapers. Integrated spectral power described regional state power, and frequency-averaged coherence described state networks. Displayed power and coherence maps were centered relative to the across-state mean. Coherence displays retained the strongest 2% of edges by absolute centered coherence. State-relative age-group PSDs likewise subtracted the mean spectrum across states within each group.

We measured fractional occupancy, mean lifetime, switching rate and mean interval for each state. Occupancy was the proportion of assigned samples, lifetime the mean duration of a contiguous visit, switching rate the number of visits per second and interval the average gap between visits. TINDA divided intervals between successive visits to a reference state into two halves and measured the occupancy difference of another state between those halves (van Es et al., 2025). Opposite directed entries were compared within age groups using one-sided paired *t*-tests. Displayed asymmetries required Bonferroni-corrected significance across 132 directed state-pair comparisons at a familywise level of 0.05 and Cohen’s *d* of at least 0.8. We constructed age-group transition matrices by collapsing consecutive state repetitions, pooling transition counts within age groups and row-normalizing the resulting matrices. Following a previous study (Guichet et al., 2025), we restricted the search to cycles involving four distinct states and ranked eligible cycles by the geometric mean of their four successive transition probabilities, including the closing edge, retaining only cycles in which each transition probability exceeded 0.03.

To characterize recurrence beyond individual state visits, we fitted a second-level HMM with four meta-states to each participant’s first-level occupancy counts in sliding windows of 16 samples (64 ms; Gohil et al., 2024). Fixed Poisson emission rates were derived from the participant’s first-level fractional occupancies and smooth circular-position weights relating the 12 first-level states to the four meta-states, and rates were normalized to a total expected count of 16 within each meta-state. We initialized transitions with a self-transition probability of 0.99 and a probability of 0.01 for the next meta-state in a directed cycle, then estimated transition probabilities from the windowed data. Of four fitting runs, we retained the one with the lowest variational free energy. A custom Viterbi-style dynamic-programming procedure combined the inferred meta-state posterior probabilities with the fitted transition and initial-state probabilities to assign a meta-state path. We used the meta-state occupied at the beginning of this path as the reference for cycle timing. Cycle durations were the intervals between successive exits from this meta-state, and participant cycle rate was the reciprocal of the mean cycle duration.

### Lifespan normative modeling

We fitted generalized additive models for location, scale and shape (GAMLSS) to 192 scalar phenotypes: 117 frequency, 18 connectivity, 8 gradient and 49 dynamics phenotypes (Rigby and Stasinopoulos, 2005; Bethlehem et al., 2022). Johnson SU (JSU) models used cubic B-spline age terms with four degrees of freedom for location and three for scale, with identity and logarithmic links, respectively. Both shape parameters were intercept-only. Fitting allowed up to 200 cycles, and the same specification was used for full-sample, bootstrap, split-half and site-omission models. For each phenotype, the response distribution was specified by equation (2):

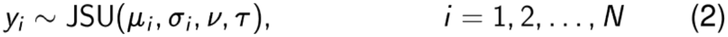

where *y_i_* is the phenotype value for participant *i*, and JSU denotes the Johnson SU distribution parameterized by the mean *μ_i_*, standard deviation *σ_i_* and shape parameters *ν* and *τ*. *N* denotes the total number of participants included in the model (*N* = 2,524). The age, sex and site effects were specified by equations (3) and (4):

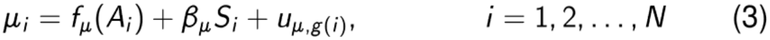

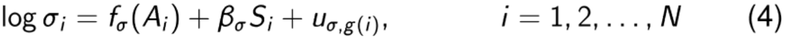

where *f_μ_* and *f_σ_* describe the age effects on the mean and log standard deviation, respectively, and include their respective intercepts. *A_i_* and *S_i_* denote age and sex, respectively. The coefficients *β_μ_* and *β_σ_* describe the corresponding sex effects. The terms *u_μ,g(i)_* and *u_σ,g(i)_* are the corresponding site-specific random intercepts, with *g*(*i*) identifying the acquisition site of participant *i*. *N* denotes the total number of participants included in the model (*N* = 2,524). The shape parameters are constant across participants to limit model complexity and improve estimation stability, whereas the mean and standard deviation vary with age, sex and acquisition site. We then estimated the 5th, 25th, 50th, 75th and 95^th^ centiles and assessed model fit using normalized quantile residuals, normal quantile–quantile plots, detrended quantile–quantile plots, residuals against age, and probability-integral-transform calibration plots.

We refitted the models to 5,000 bootstrap resamplings drawn with replacement within age-by-sex strata. Age strata used ten equal-width bins from the minimum sampled age to 80 years and a separate older-age bin. The numerical first derivative of the median defined the growth-rate curve. Pointwise 95% intervals used derivative percentiles across bootstrap curves. For zero-crossing extraction, derivatives were Gaussian-smoothed with a standard deviation of 1.5 grid samples. Crossing ages were refined by linear interpolation and classified as peaks or troughs by crossing direction. Each full-sample crossing was matched to the nearest same-direction bootstrap crossing within a window covering 4% of the prediction grid, approximately four years. Matches farther than 2.5 median absolute deviations from their median were removed. Full-sample peaks and troughs and their bootstrap age intervals are summarized in Extended Data Fig. 7.

### Lifespan trajectory visualization

We applied ComBat with generalized additive models (ComBat-GAM) to reduce site effects while preserving smooth age effects and a fixed effect of sex (Pomponio et al., 2020; Nugent et al., 2026). We defined 12 ordered age groups using lower age bounds of 6, 9, 12, 16, 20, 25, 30, 35, 45, 55, 65 and 75 years. Each group ended before the next boundary; the oldest group was open-ended. We represented each age group by a profile vector containing regional values for frequency-related phenotypes, upper-triangular edges for functional connectomes, parcel coordinates for S–A gradients, or upper-triangular FO-asymmetry entries. Pearson correlations produced age-group similarity matrices. We identified contiguous lifespan phases using average-linkage agglomerative clustering of the correlation-distance matrix. A temporal adjacency constraint restricted merging to neighboring age groups or contiguous sets of age groups. We evaluated solutions with two to ten clusters and retained the one with the highest silhouette score. We used two-dimensional metric multidimensional scaling to display relationships among age-group profiles. For regional frequency, functional connectivity and gradient profiles, dissimilarities were Euclidean distances between the original profile vectors. For FO asymmetries, they were Euclidean distances between rows of the age-group correlation matrix.

### Multivariate analysis of electrophysiological phenotypes

The multivariate analysis in Fig. 6 focused on 25 frequency and connectivity summaries: five mean frequency-specific amplitude-envelope correlations, mean PSD correlation, five mean aperiodic-adjusted powers, mean aperiodic exponent and offset, five mean peak frequencies, five mean peak powers, a beta-burst temporal component and mean burst amplitude. Gradient and HMM summaries were excluded from this PCA and from the shared-transition analysis.

The burst temporal component was the first PC of standardized mean burst lifetime, interval, occupancy and rate, oriented toward a positive lifetime loading. An auxiliary Gaussian generalized additive model, fitted by restricted maximum likelihood, tested nonlinear age associations using a cubic regression spline, adjusting for sex and site (Wood, 2011). Approximate *F*-test *P* values were adjusted across all phenotypes with the Benjamini–Hochberg procedure (Wood, 2013).

Horn’s parallel analysis compared ordered observed eigenvalues with the rank-specific 95th percentiles from 5,000 independent standardized Gaussian matrices of identical dimensions (Horn, 1965). Components were retained sequentially until the first observed eigenvalue failed to exceed its threshold. Signs were oriented so that each component’s largest absolute coefficient was positive. Six components were retained. Feature–PC associations were Pearson correlations between standardized observations and participant PC scores.

### Shared transitions and lifespan stages

To estimate shared transitions, we fitted joint continuous piecewise-linear models directly to the 25 standardized participant-level phenotypes, rather than to PCA scores. Models contained linear age, sex and *K* shared-boundary hinge terms, with an unrestricted common residual covariance. For each candidate number of boundaries from zero to five, fitting minimized the Gaussian residual log determinant, with feature scaling and sex effects estimated within the relevant fitting sample. Boundaries were constrained to 10–75 years, separated by at least eight years and required at least 100 participants per stage. Full-sample optimization combined differential evolution with constrained sequential least squares programming refinement; bootstrap models used local refinement initialized at the corresponding full-sample solution. The participant-level model is given in equation (5):

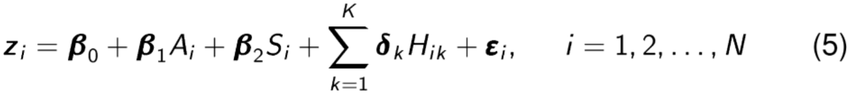

where ***z****_i_* is the vector of 25 standardized phenotype values for participant *i*. The coefficient vectors ***β****_0_*, ***β***_1_ and ***β***_2_ contain the phenotype-specific intercepts, age coefficients and sex coefficients, respectively. *A_i_* and *S_i_* denote age and sex, respectively. The sum runs over *K* shared age boundaries, indexed by *k*. At each boundary, ***δ****_k_* contains the phenotype-specific changes in age slopes, and *H_ik_* is the hinge term, which is zero at or before that boundary and increases linearly with age thereafter. The residual vector ***ε****_i_* follows a multivariate Gaussian distribution with zero mean and an unrestricted covariance matrix common to all participants. *N* denotes the total number of participants included in the model (*N* = 2,524). Note that age and hinge terms were rescaled for numerical stability.

To assess the stability of transition-count selection under resampling, we fitted models with zero to five shared boundaries in 5,000 site-stratified participant bootstrap resamples and selected *K* by minimum BIC within each resample. The most frequently selected *K* defined the primary stage description, which was then fitted to the full sample to estimate transition ages. BIC counted phenotype-specific regression coefficients, shared boundaries and the unrestricted covariance parameters. Five-fold cross-validation, stratified by 5-year age bins, assessed held-out Gaussian negative log likelihood and mean squared error as secondary predictive diagnostics.

The uncertainty of boundary age was estimated from bootstrap fits with *K* fixed at the selected value of three. The 95% confidence intervals were percentile intervals of these fixed-*K* boundary ages. To quantify joint uncertainty in boundary number and timing, we also retained the BIC-selected model within each of the 5,000 site-stratified resamples and matched its boundaries one-to-one to the primary model’s boundaries within five years. Selected-*K* frequencies and boundary-age distributions are shown in Extended Data Fig. 9c. Note that bootstrap resampling used previously harmonized participant-level phenotypes.

### Age associations and age prediction within lifespan stages

Within each of the four stages, we used Pearson correlations to assess how each sex-adjusted phenotype was related to age, and applied Benjamini–Hochberg correction across all 100 correlations (25 phenotypes × 4 stages). We also fitted a separate LASSO model in each stage to predict age from the 25 phenotypes. We used nested five-fold cross-validation, in which the outer folds evaluated predictions for held-out participants and the inner folds selected the penalty strength from 80 logarithmically spaced values between 10^−3^ and 10^0.5^. Phenotypes and age were standardized using only the training data in each fold. We chose the strongest penalty whose mean validation error was within one standard error of the lowest mean error. Prediction performance was measured by *R*^2^ and mean absolute error in years, using the held-out predictions.

For each stage, the strongest displayed predictor was the phenotype with the largest absolute LASSO coefficient in the model fitted to all participants in that stage. The strongest age association was the phenotype with the largest absolute Pearson correlation. Separately, we applied Benjamini–Hochberg correction across all pairwise stage comparisons of principal component scores.

### Sensitivity analyses

We refitted scalar normative models in two halves formed by alternating age-ordered participants within each site-by-sex stratum, and after omitting each site in turn. Curve agreement used CCC and root-mean-square error standardized by the full-sample phenotype standard deviation. Evaluated ages required at least 15 participants, or 0.5% of the relevant sample if larger, within five years in every compared sample. Split-half and omitted-site extrema were matched to full-sample crossings of the same direction within their reference intervals extended by three years, restricted to ages 10–75.

We assessed harmonization with site-associated partial *R*^2^ adjusted for nonlinear age and sex and age-associated partial *R*^2^ adjusted for sex and site. Site diagnostics were restricted to ages with at least ten nearby participants at each of three sites within five years. Site decodability used participant-grouped, site-stratified cross-validation and class-balanced logistic regression after training-fold age/sex residualization and scaling, retaining sites with at least 20 observations.

We summarized site coverage in 5-year age bins with the number of sites contributing at least five participants and the largest-site fraction. We used bias-corrected Cramer’s *V* to assess whether the distribution of age groups differed across sites, and tested significance by randomly shuffling participants’ site labels 20,000 times. To assess whether uneven site representation affected the results, we generated 1,000 balanced resamples. Within each age bin containing participants from at least two eligible sites, we sampled the same number of participants from each site, with replacement. This number was set by the eligible site with the fewest participants in that bin. We robustly standardized the phenotypes and fitted ridge regression models with cubic B-spline terms for age, sex and site effects, and age-by-site interactions. Sex and site indicators were centered within each fitting sample, and interaction terms were divided by two. To obtain population-level age curves, we set the centered sex, site and interaction terms to zero. We then used CCC to compare the full-sample curve with the median curve from the balanced resamples over the shared age range.

## DATA AVAILABILITY

The publicly available MEG datasets analyzed in this study can be accessed from the following repositories: the Cambridge Centre for Ageing and Neuroscience dataset (Cam-CAN; Taylor et al., 2017; https://cam-can.mrc-cbu.cam.ac.uk/dataset); the Open MEG Archive (OMEGA; Niso et al., 2016; https://www.mcgill.ca/bic/neuroinformatics/omega); the Human Connectome Project Young Adult MEG dataset (HCP-MEG; Larson-Prior et al., 2013; https://www.humanconnectome.org/study/hcp-young-adult); the Welsh Advanced Neuroimaging Database (WAND; McNabb et al., 2025; https://git.cardiff.ac.uk/cubric/wand); the Boys Town National Research Hospital dataset (BTH; Rempe et al., 2023; https://cdn.boystown.org/media/Rempe_Ott_PNAS_2023_Data.zip); the Mother of Unification Studies dataset (MoUS; Schoffelen et al., 2019; https://doi.org/10.34973/37n0-yc51); the University of Birmingham component of the Multi-center MEG–EEG Dataset for Studying Conscious Visual Perception (UoB; L. Liu et al., 2026; https://doi.org/10.17617/1.WQA3-WK71); the Swedish National Facility for MEG Parkinson’s disease dataset (NatMEG-PD; Vinding et al., 2024; https://doi.org/10.25493/DSY2-W2P); the Dataset for Mood Induction in Adolescents with Major Depressive Disorder and Healthy Controls (NIMH2021; Liuzzi et al., 2022; https://openneuro.org/datasets/ds003568); the National Institute of Mental Health (NIMH) Intramural Healthy Volunteer dataset (NIMH2022; Nugent et al., 2022; https://openneuro.org/datasets/ds005752); and the Dataset for Frequency Tagging of Syntactic Structure or Lexical Properties (MMC; Kalenkovich et al., 2022; https://openneuro.org/datasets/ds003703). The TIANTAN dataset (Liao et al., 2026) cannot be made publicly available because it contains sensitive personal information collected in clinical settings and is subject to institutional ethical and privacy restrictions. The PKU-EC (eyes closed) and PKU-EO (eyes open) datasets comprise MEG recordings acquired at the Center for MRI Research, Peking University, Beijing, China, as part of previously published studies (Shu et al., 2020; Lyu et al., 2025; Xu et al., 2025; L. Liu et al., 2026; Wang et al., 2026). Dataset descriptions, access conditions, and other relevant information are provided in the corresponding publications. Additional resources used in this study are publicly available. The fs_LR_32k cortical surface is available from the Brain Analysis Library of Spatial maps and Atlases (BALSA; van Essen et al., 2017; https://balsa.wustl.edu/). The canonical HMMs pretrained on the Cam-CAN dataset are available at https://github.com/OHBA-analysis/Canonical-HMM-Networks/ (Gohil et al., 2026). The 54-region-version Desikan–Killiany cortical parcellation is available at https://github.com/OHBA-analysis/osl-dynamics/. Source data are provided with this paper.

## CODE AVAILABILITY

The code for preprocessing and analysis used in this study will be made publicly available upon acceptance. Software packages used herein also include Python v3.13.16 (https://www.python.org), R v4.6.1 (https://www.r-project.org), FreeSurfer v8.2.0 (https://surfer.nmr.mgh.harvard.edu/fswiki), FMRIB Software Library v6.0.7.22 (https://fsl.fmrib.ox.ac.uk/fsl/docs), The Connectome Workbench v2.2.1 (https://www.humanconnectome.org/software/connectome-workbench), GAMLSS R package v5.5.0 (https://www.gamlss.com), ggplot2 R package v4.0.3 (https://ggplot2.tidyverse.org), ggseg R package v2.2.1 (https://github.com/ggsegverse/ggseg), ggsegSchaefer R package v2.0.3 (https://github.com/ggsegverse/ggsegSchaefer), MNE-Python package v1.13.2 (https://mne.tools/), MNE-ICALabel package v0.9.0 (https://mne.tools/mne-icalabel), OSL-dynamics package v3.2.3 (https://osl-dynamics.readthedocs.io/en/latest/), Specparam package v2.0.0rc7 (https://specparam-tools.github.io/), Pingouin package v0.7.0 (https://pingouin-stats.org/) and BrainSpace package v0.2.1 (https://brainspace.readthedocs.io/en/latest/). Part of the analysis code was adapted from the MEGaNorm package v0.2.1 (https://github.com/ML4PNP/MEGaNorm) and Neuroharmonize package v2.5.0 (https://github.com/rpomponio/neuroHarmonize). The Pseudo-MRI Engine, which warps a structural MRI template to a participant’s digitized head shape points, is publicly available at https://github.com/neurosignal/pseudo-MRI-engine/. The manual artifact annotations generated in this study also provided training labels for MEGFlow, supporting the development of automated artifact detection for large-scale MEG preprocessing. MEGFlow package (v1.0.0), a pipeline for scalable, reproducible and automatic MEG and EEG data preprocessing, is available on a GitHub repository (https://github.com/jgaolab/megflow).

## AUTHOR CONTRIBUTIONS

W.X., B.L., and J.-H.G. conceived the study and designed the methodology. W.X. and P.L. curated and preprocessed the publicly available magnetoencephalography datasets and performed the analyses. W.X., P.L., and X.W. developed the analytical framework and generated the visualizations. W.X., P.L., X.W., H.C., and B.L. interpreted the findings. B.L. and J.-H.G. supervised the project, and J.-H.G. acquired funding. W.X., X.W., B.L., and J.-H.G. drafted the manuscript. All authors reviewed and revised the manuscript and approved the final version.

## ACKNOWLEDGEMENTS

This work was supported by the National Natural Science Foundation of China (82327806, W2431053), the National Science and Technology Innovation 2030 Major Program (2021ZD0200506, 2021ZD0200500, and 2022ZD0206000), and Changping Laboratory (2026B-03-01). We also thank the National Center for Protein Sciences at Peking University in Beijing, China, for assistance in data analysis.

---

**Extended Data Fig. 1.**
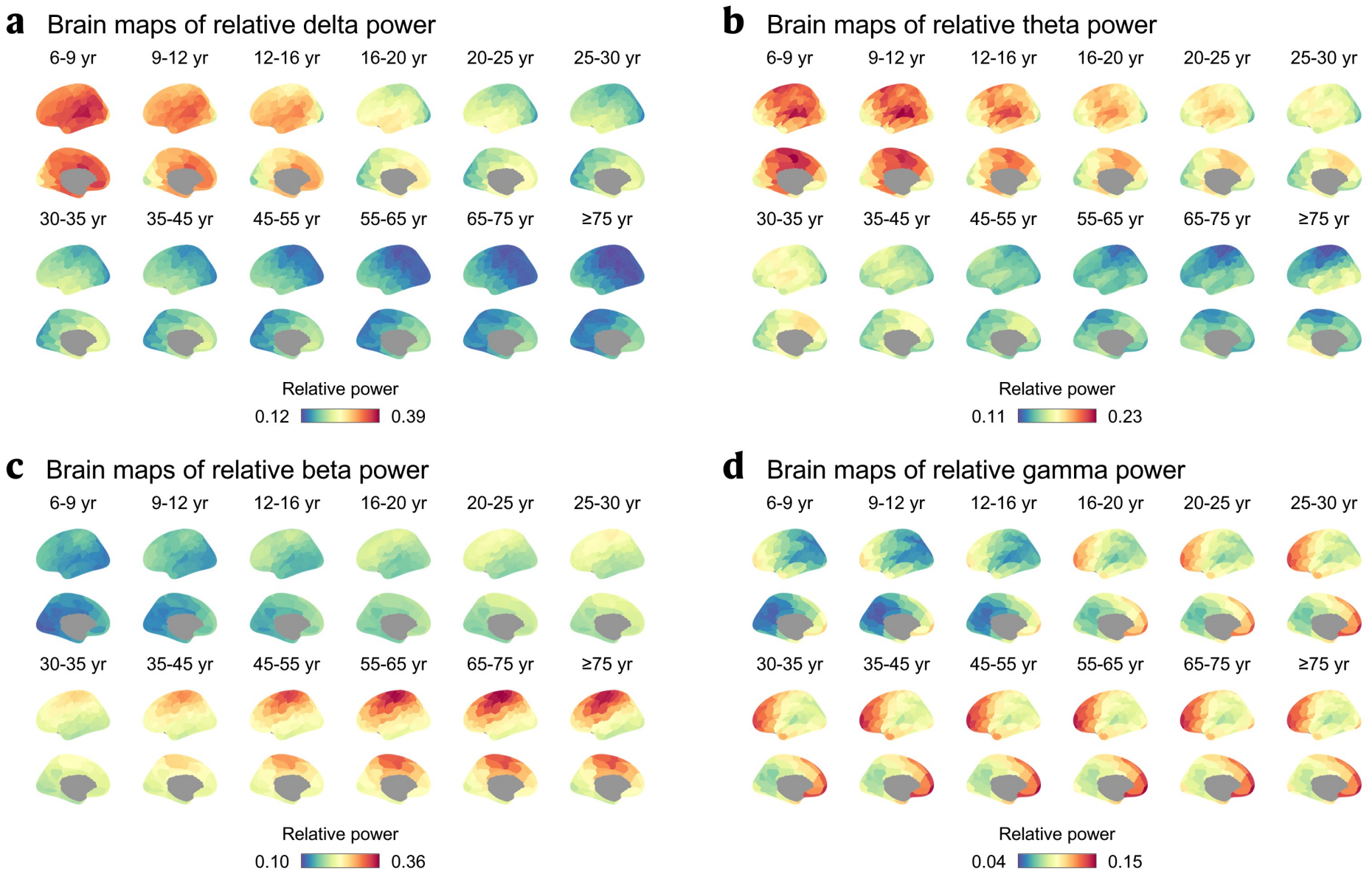
Brain maps of relative power. **a-d, Brain maps of relative delta-, theta-, beta- and gamma power.** yr, year.

**Extended Data Fig. 2.**
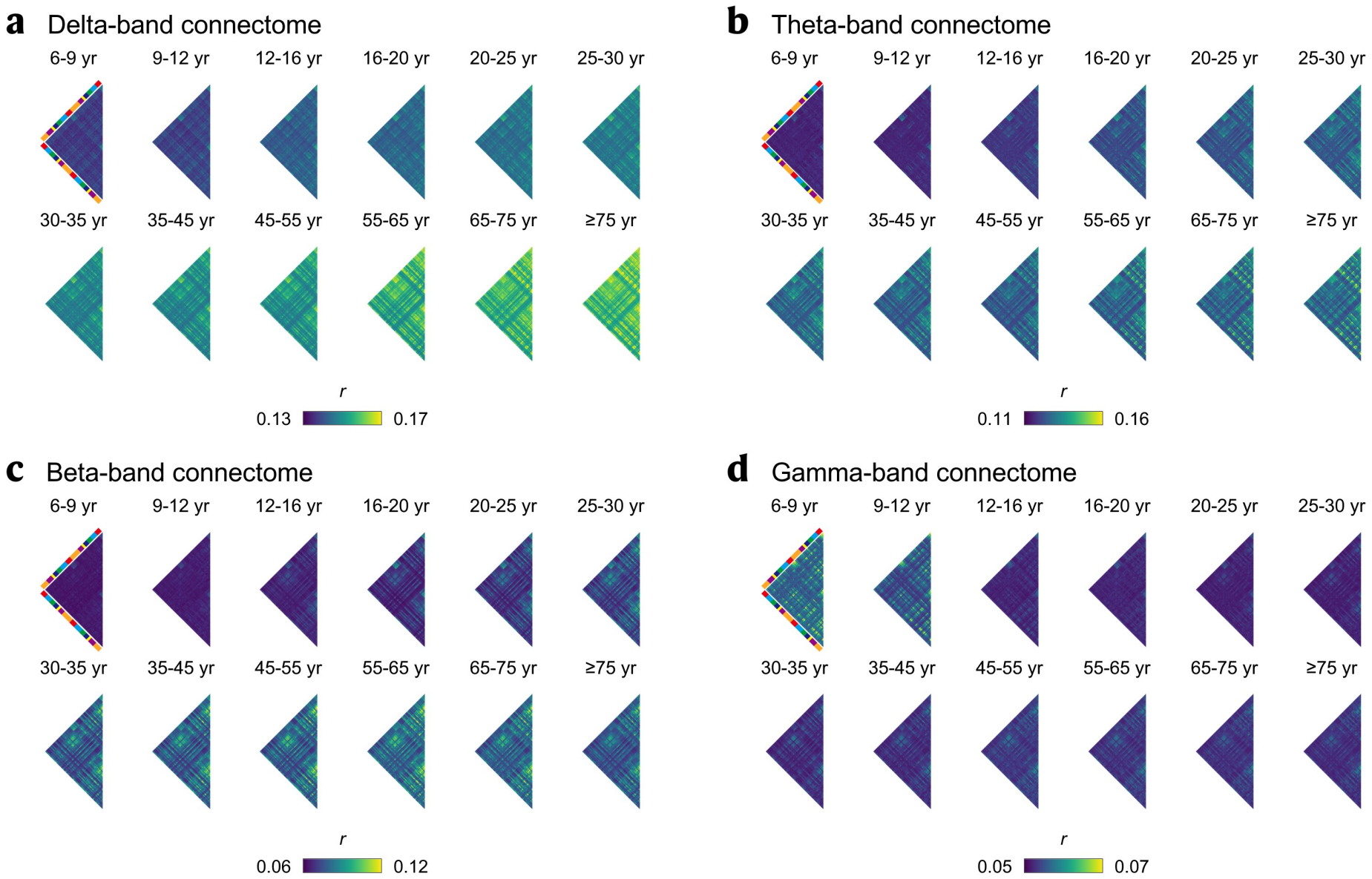
Frequency-resolved functional connectomes. **a-d, Delta-, theta-, beta- and gamma-band connectomes.** yr, year.

**Extended Data Fig. 3.**
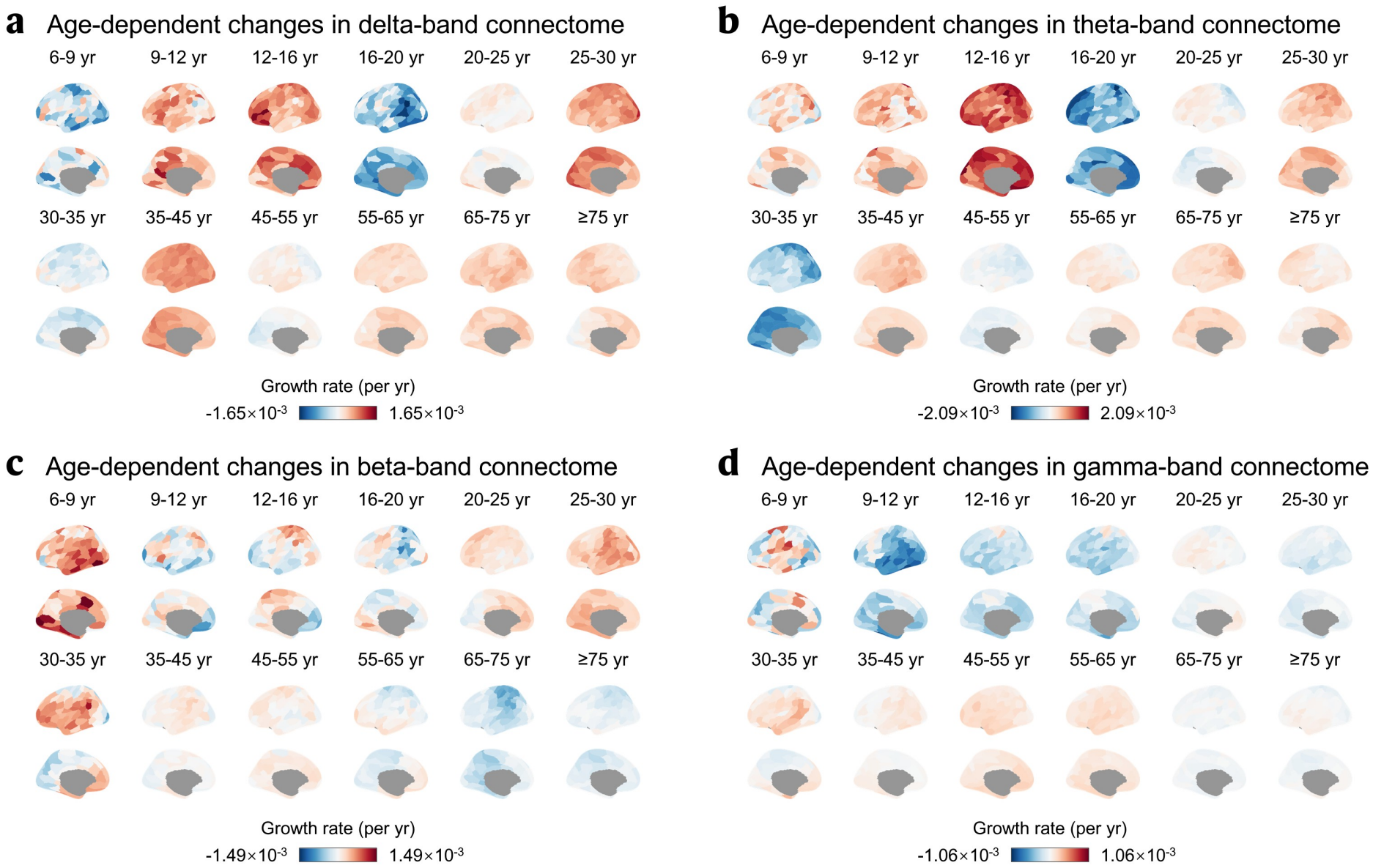
Age-dependent changes in functional connectome. **a-d, Age-dependent changes in delta-, theta-, beta- and gamma-band connectomes.** yr, year.

**Extended Data Fig. 4.**
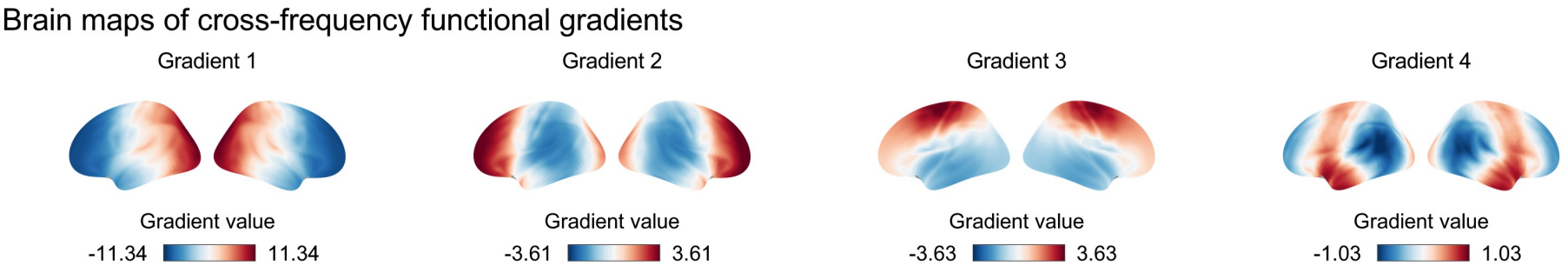
Brain maps of cross-frequency functional gradients. The maps show values of the four cross-frequency functional gradients, averaged across all participants.

**Extended Data Fig. 5.**
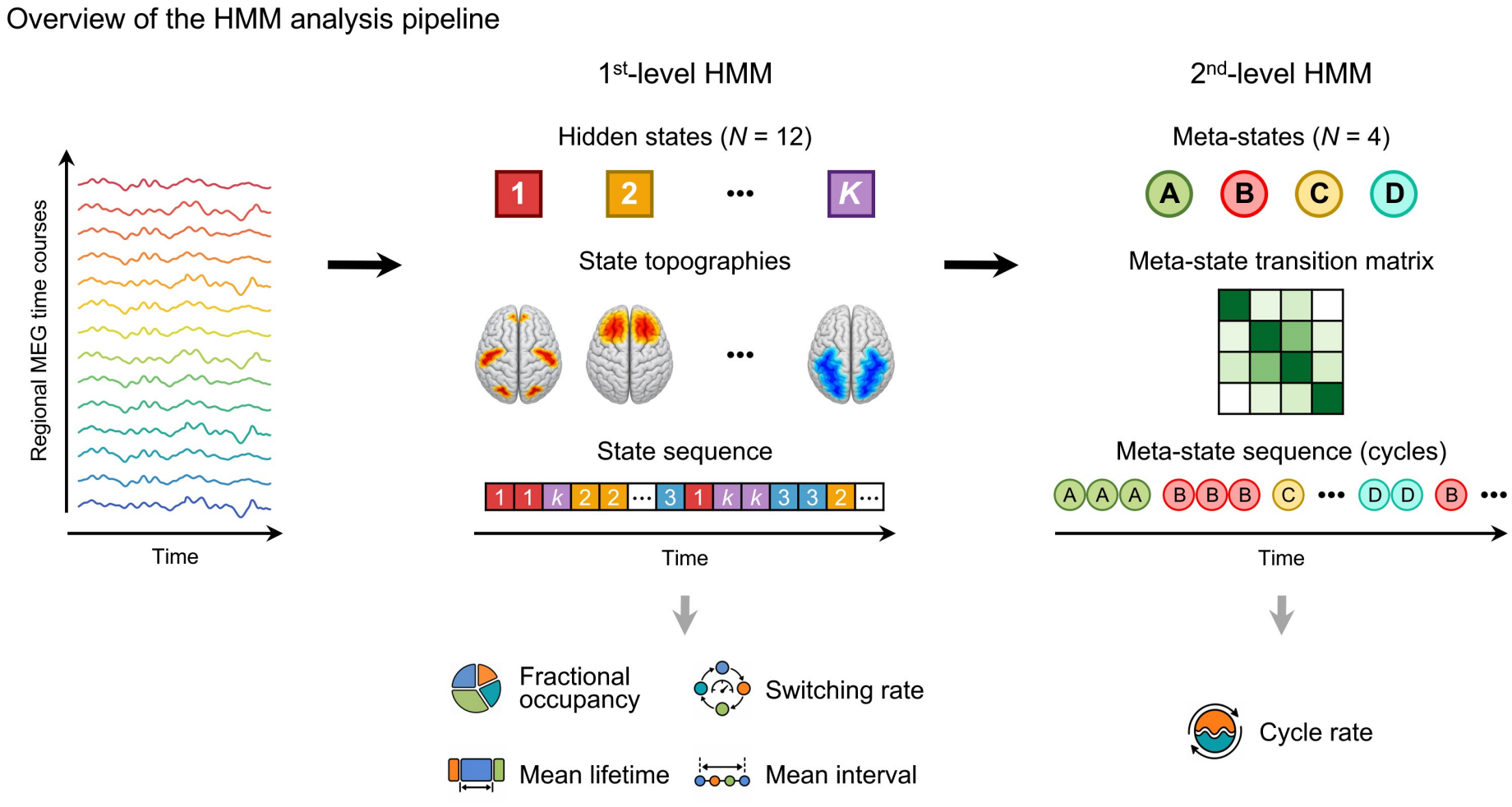
Overview of the HMM analysis pipeline. Parcellated MEG time courses were projected onto 12 canonical HMM states, yielding fractional occupancy, mean lifetime, switching rate and mean interval. Windowed state-assignment counts entered a four-meta-state second-level model. Its transitions and sequences characterized higher-order cycling. HMM, hidden Markov model.

**Extended Data Fig. 6.**
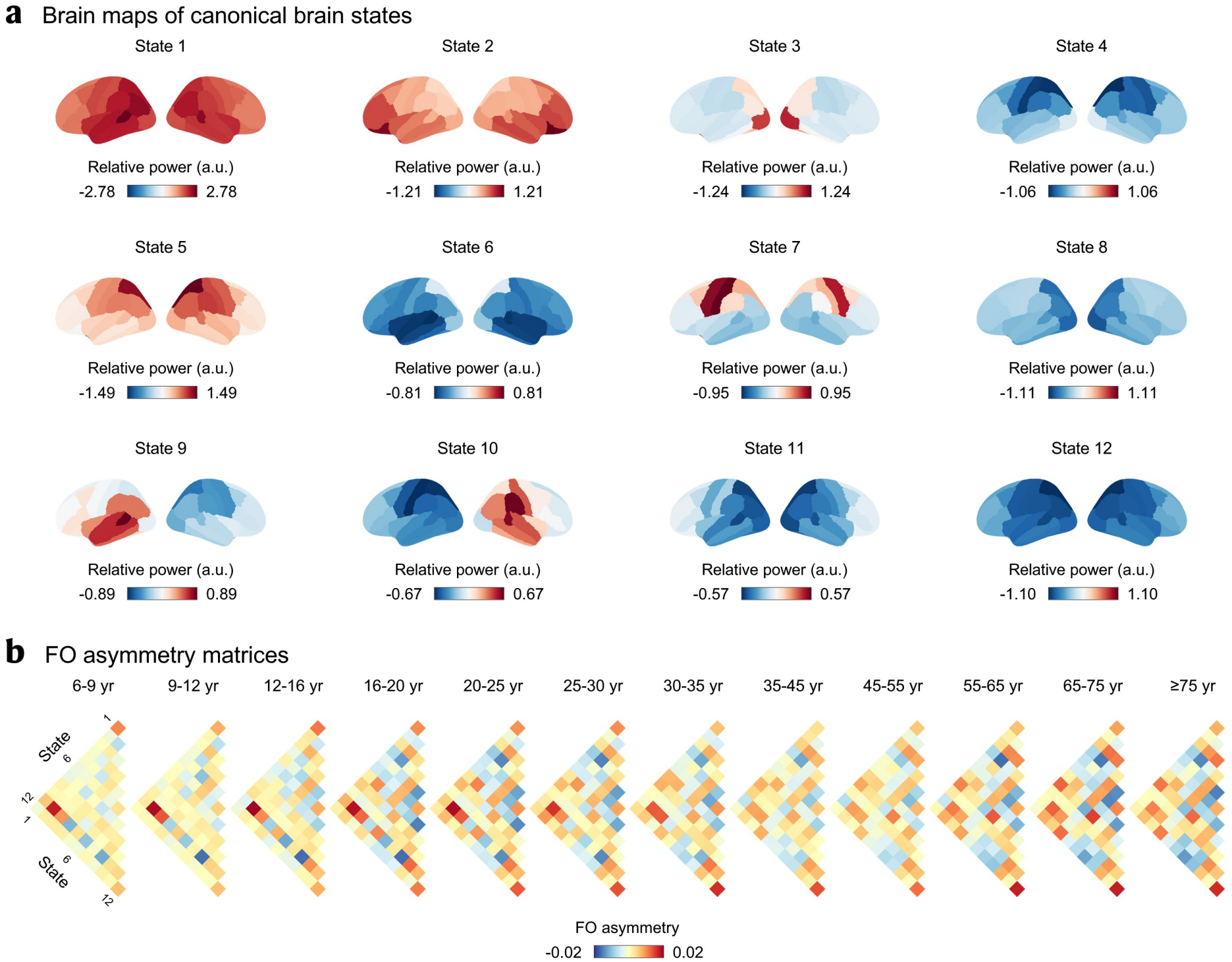
Canonical brain states and fractional occupancies. **a, Brain maps of canonical brain states.** Power is expressed relative to the mean across all 12 states. **b, FO asymmetry matrices.** The matrices show age-group-averaged FO asymmetries, as defined in Fig. 5d. FO, fractional occupancy. a.u., arbitrary units. yr, year.

**Extended Data Fig. 7.**
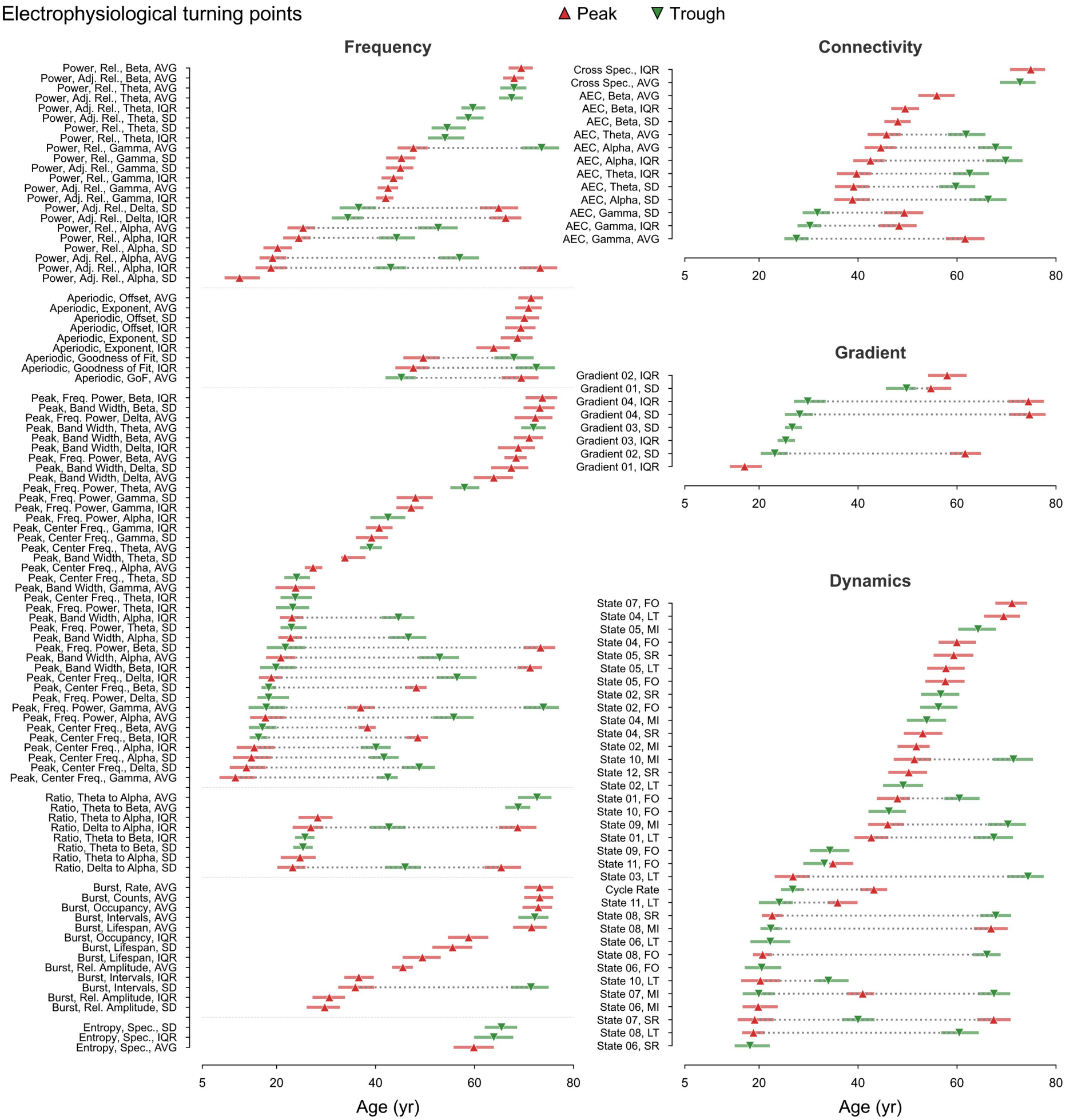
Electrophysiological turning points. Upward red triangles mark peaks, and downward green triangles mark troughs. Horizontal bars show the 95% bootstrap confidence intervals for their ages. Dotted gray lines connect turning points of the same phenotype. Rows are grouped by hierarchy and frequency subtype. Adj., aperiodic-adjusted. Rel., relative. AEC, amplitude-envelope correlation. Freq., frequency. Spec., spectral. Cross Spec., cross-frequency spectral correlation. AVG, mean. SD, standard deviation. IQR, interquartile range. FO, fractional occupancy. LT, mean lifetime. SR, switching rate. MI, mean interval. GoF, goodness of fit. yr, year.

**Extended Data Fig. 8.**
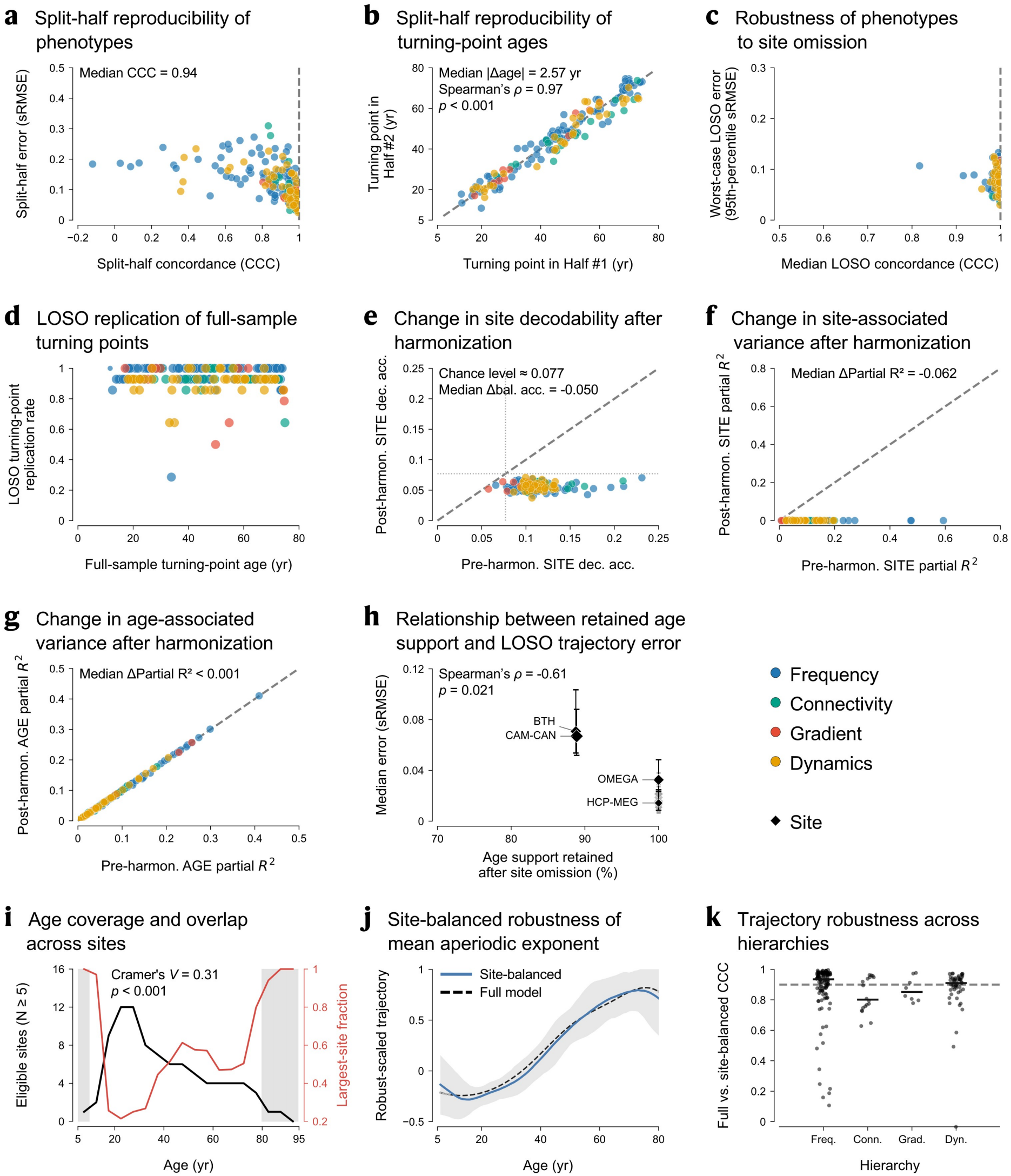
Sensitivity analysis on electrophysiological phenotypes. **a, Split-half reproducibility of phenotypes.** Concordance and normalized trajectory error are shown for 192 phenotypes in two age-balanced halves. **b, Split-half reproducibility of turning-point ages.** The comparison includes the 151 turning points recovered in both halves (two-sided Spearman *ρ* = 0.97, *P* < 0.001). **c, Robustness of phenotypes to site omission.** Across 14 LOSO folds, phenotypes are summarized by median concordance and 95th-percentile normalized trajectory error. **d, LOSO replication of full-sample turning points. e, Change in site decodability after harmonization.** The panel compares balanced site-classification accuracy after fold-wise age/sex residualization (chance level ≈ 0.077; median change in balanced accuracy = −0.050). **f, Change in site-associated variance after harmonization.** The panel shows partial *R*^2^ adjusted for nonlinear age and sex (median change in partial *R*^2^ = −0.062). **g, Change in age-associated variance after harmonization.** The same metric is adjusted for sex and site. **h, Relationship between retained age support and LOSO trajectory error.** The comparison includes 14 site omissions. Bars show the error IQR (two-sided Spearman *ρ* = −0.61, *P* = 0.021). **i, Age coverage and overlap across sites.** The black line indicates the number of eligible sites (≥5 participants per 5-year bin), and the red line indicates the largest-site fraction. Gray shading indicates bins with fewer than two eligible sites. Cramer’s *V* was tested with 20,000 site-label permutations. **j, Site-balanced robustness of mean aperiodic exponent**, as an exemplar phenotype. The dashed black line denotes the full-sample spline, the blue line the median across 1,000 site-balanced resamples and the gray shading the 95% CI. **k, Trajectory robustness across hierarchies.** Full-versus-balanced concordance is shown for 189 eligible phenotypes, excluding three fit-quality summaries. Black bars show hierarchy medians. In panels **a–g**, colors identify the four hierarchies. In panels **a** and **c**, dashed lines mark CCC = 1. In panels **b** and **e–g**, dashed lines mark identity. In panel **e**, dotted lines mark chance level. In panels **k**, dashed line marks CCC = 0.9. LOSO, leave-one-site-out. harmon., harmonization. dec., decoding. Freq., frequency. Conn., connectivity. Grad., gradient. Dyn., dynamics. CCC, Lin’s concordance correlation coefficient. sRMSE, root-mean-square error normalized by standard deviation. bal, balanced. acc, accuracy. yr, year.

**Extended Data Fig. 9.**
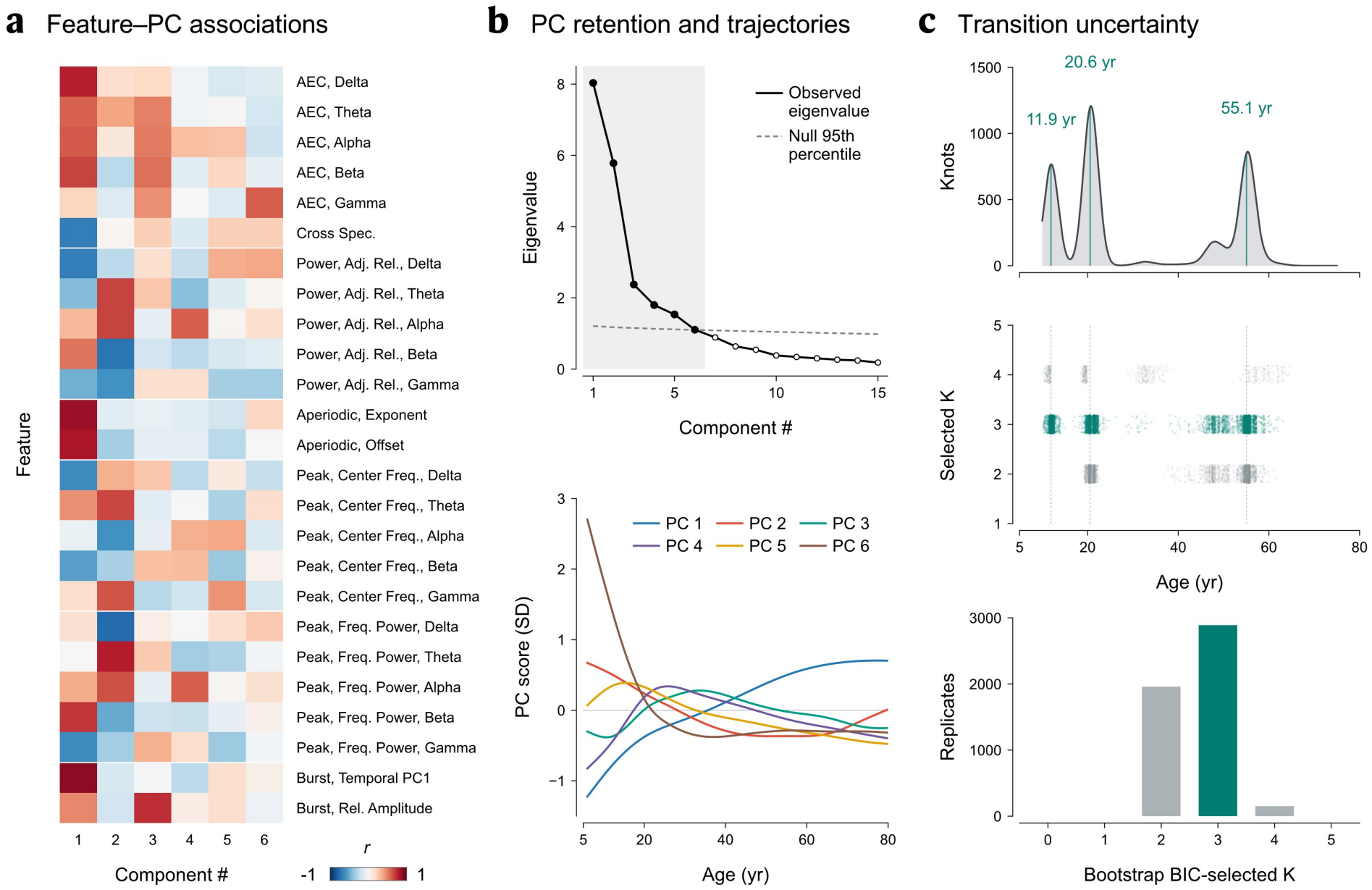
Multivariate structure and stage uncertainty. **a, Feature-PC associations.** The heatmap shows correlations between the 25 phenotypes and the six retained principal components. **b, PC retention and trajectories**. The top panel compares observed eigenvalues (solid black line) with the 95th percentile of eigenvalues (dashed line) from 5,000 random Gaussian matrices. The first six principal components had eigenvalues above this threshold and were retained. The bottom panel shows age trajectories of the six retained PCs, expressed in standard deviations of individual scores. **c, Transition uncertainty**. The top panel shows the density of transition ages from the BIC-selected models across 5,000 site-stratified participant bootstrap resamples. The middle panel shows selected transition ages (knots) by selected count *K*. Green and gray identify *K* = 3 and other counts, respectively. Vertical lines mark the three transition ages of the primary model. The bottom panel shows the bootstrap distribution of BIC-selected *K*: 1,959, 2,889 and 152 resamples selected two, three and four transitions, respectively. The modal count, *K* = 3, defined the primary four-stage description. AEC, amplitude-envelope correlation. Adj., aperiodic-adjusted. Rel., relative. Freq., frequency. Cross Spec., cross-frequency spectral correlation. BIC, Bayesian information criterion. SD, standard deviation. PC, principal component. yr, year.

## SUPPLEMENTARY MATERIAL

This file includes lifespan trajectory plots for 192 cortical electrophysiological phenotypes, showing fitted centiles, annual growth rates, turning-point ages, and statistical summaries of age associations.

The following 192 phenotype plots share a common layout. Each title identifies the hierarchy and phenotype. Fitted centiles are shown on the left panel, and the annual growth rate curve is shown on the right panel. Solid, dashed and dotted curves denote the median, 25th/75th and 5th/95th centiles, respectively. Blue dots are adjusted for fitted site and sex effects. Shading around the growth rate curve and 95% confidence intervals around the turning ages were estimated from 5,000 bootstrap resamplings. Upward red and downward green triangles identify peaks and troughs, respectively, with 95% bootstrap confidence intervals for their ages denoted in parentheses. The horizontal line marks zero growth. Asterisks summarize an approximate *F*-test of the smooth age term in an auxiliary Gaussian generalized additive model (GAM), adjusted for sex and site, with Benjamini–Hochberg correction across all 192 phenotypes. One, two and three asterisks indicate adjusted *P* < 0.05, *P* < 0.01 and *P* < 0.001, respectively. n.s. denotes a nonsignificant age effect. SD, standard deviation. IQR, interquartile range. yr, year.

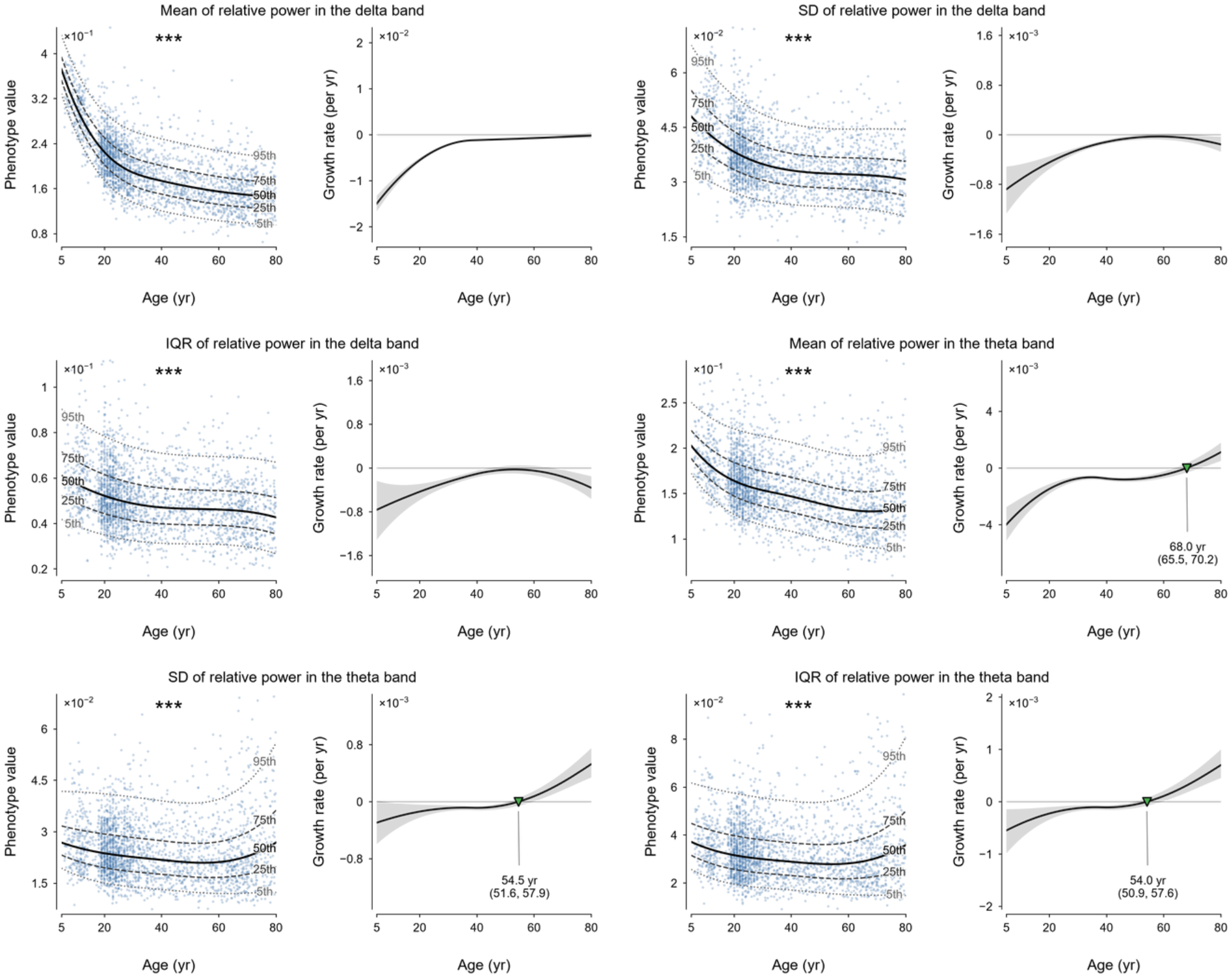

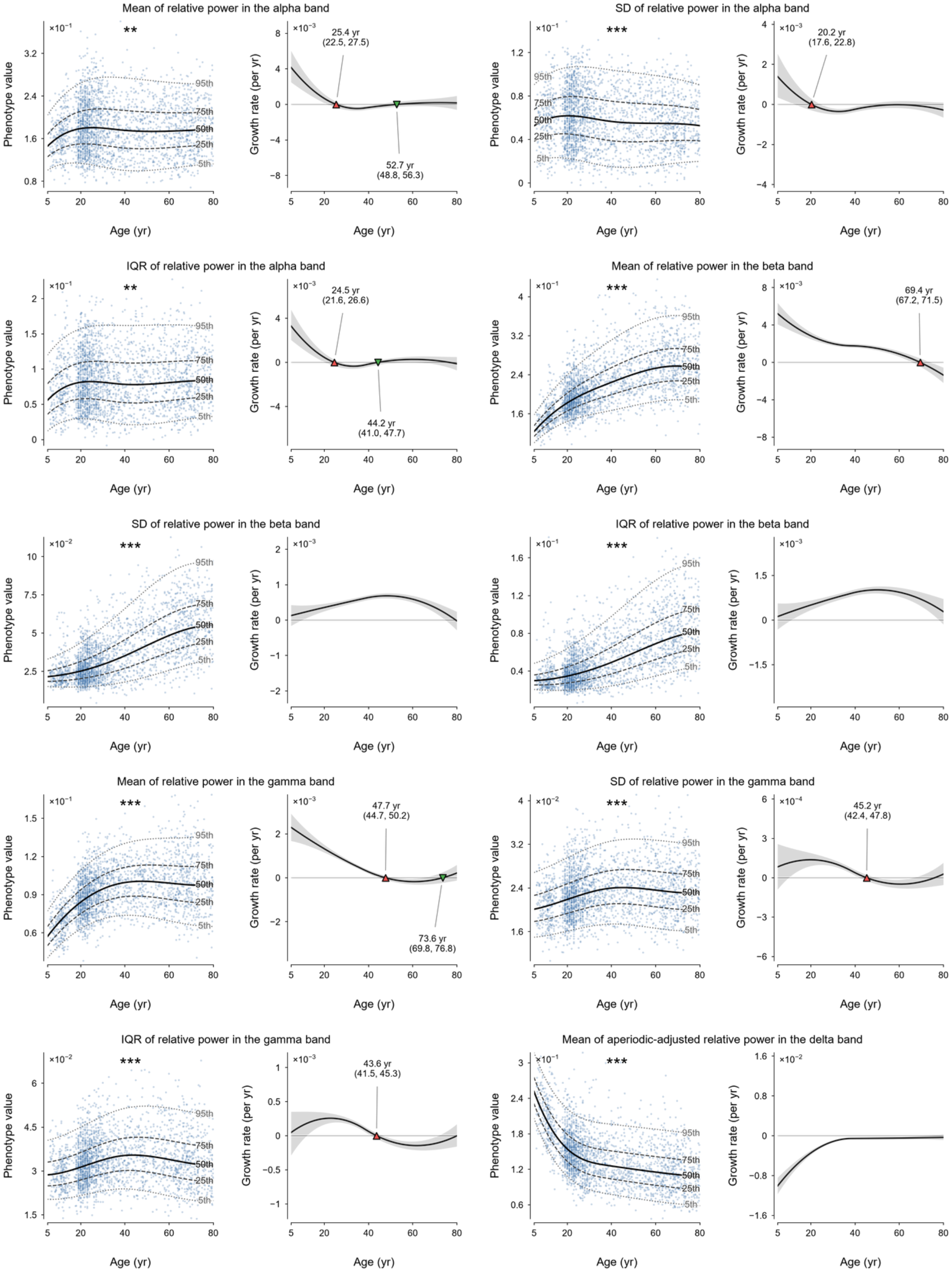

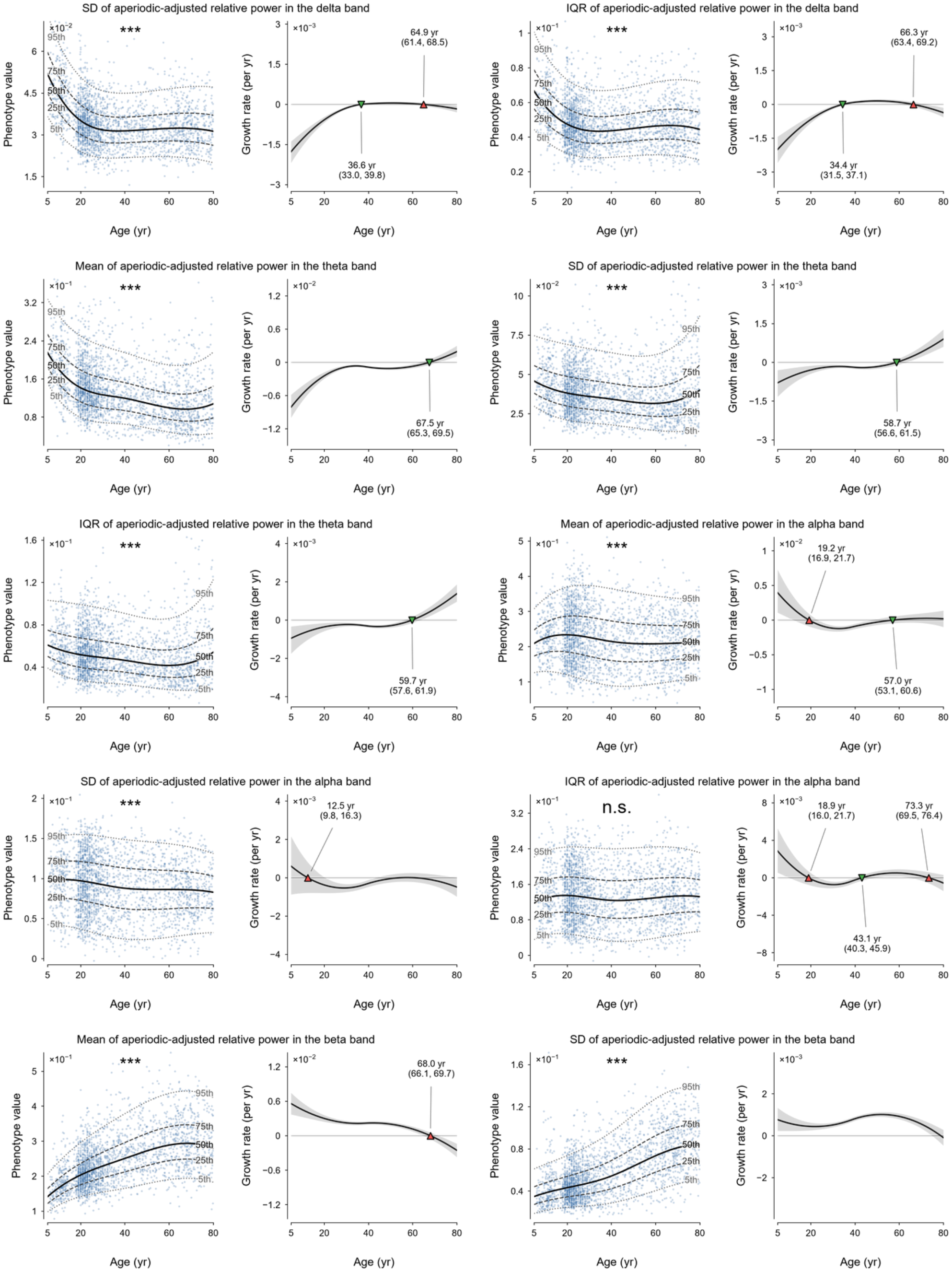

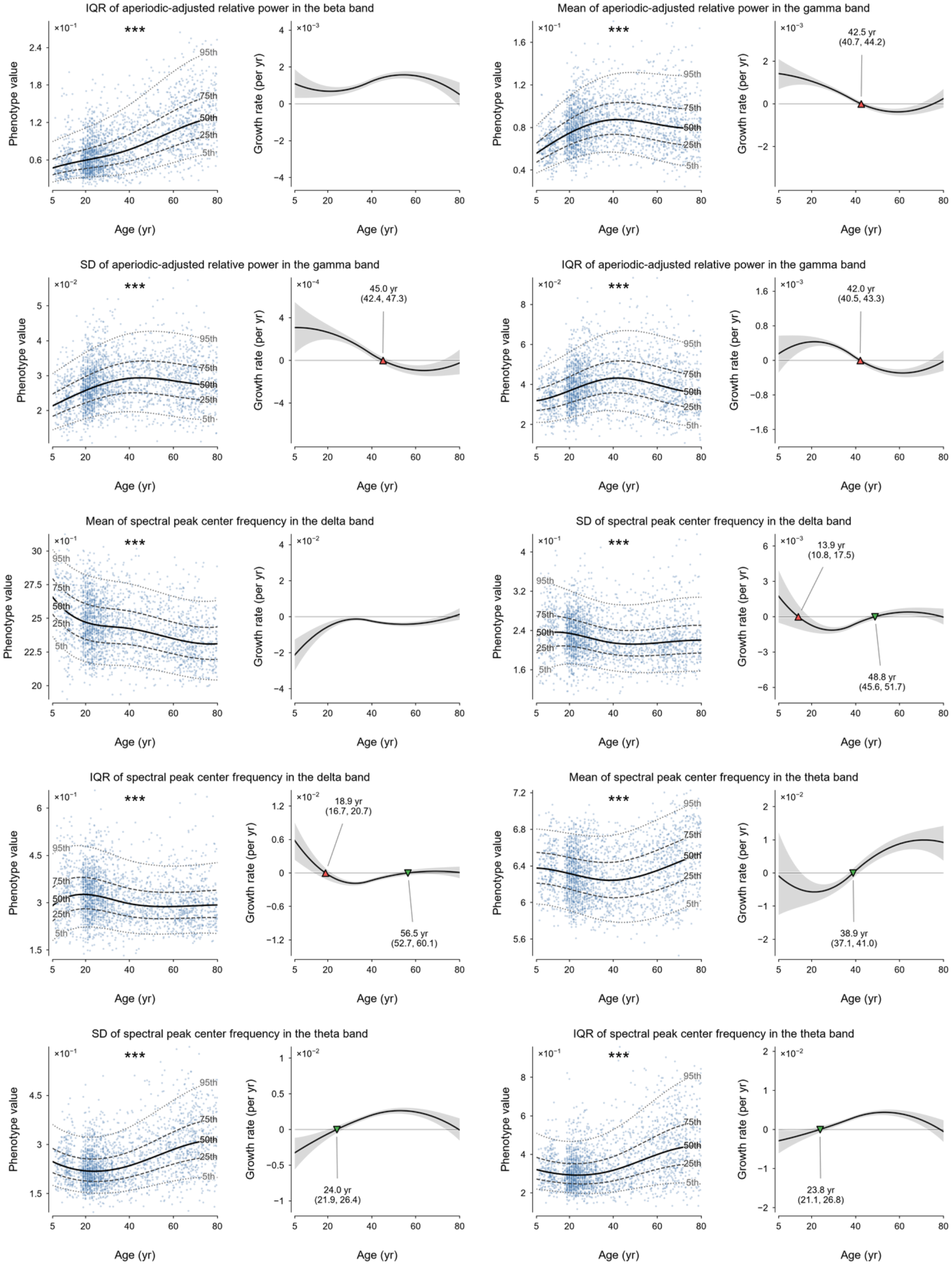

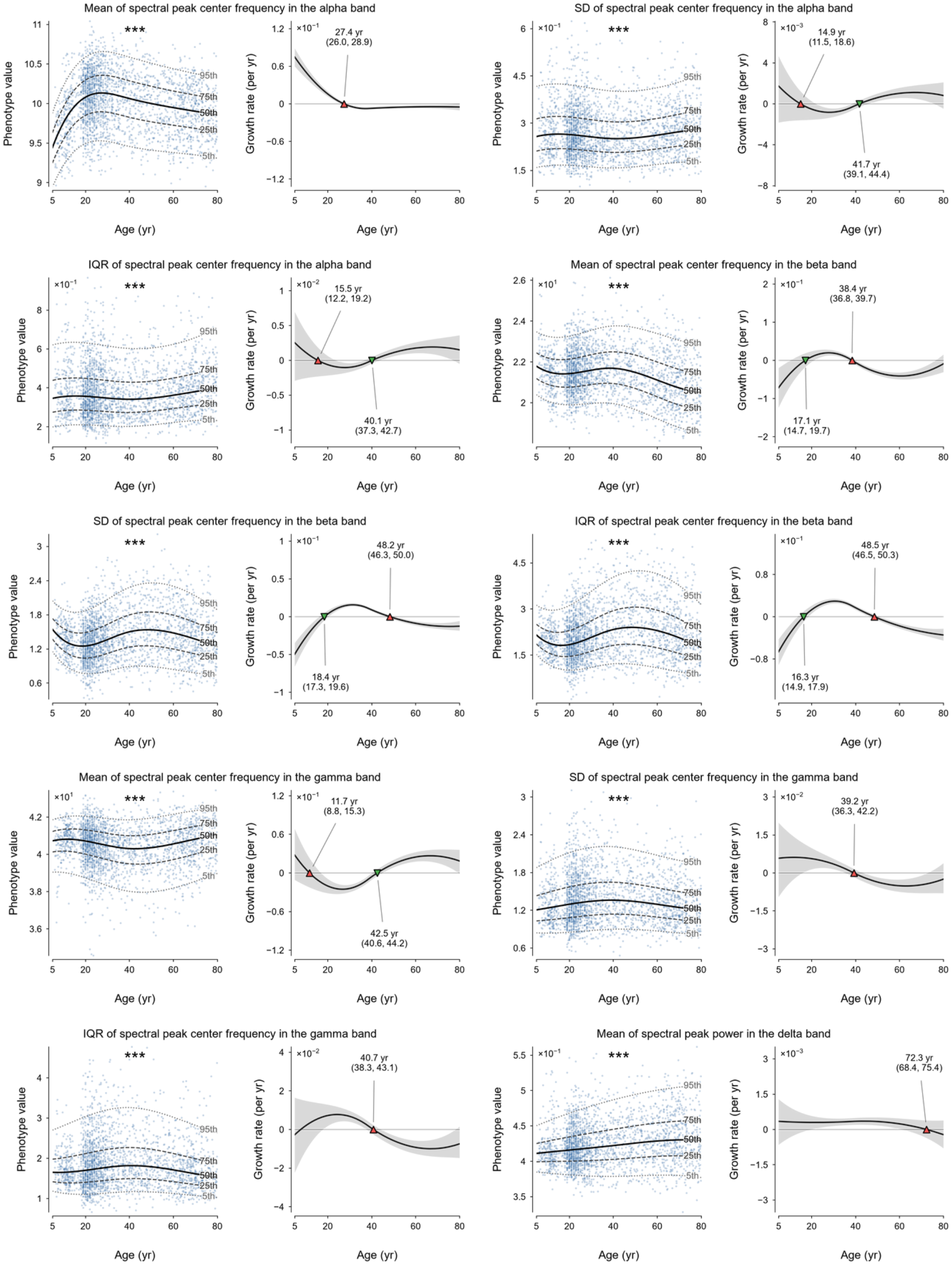

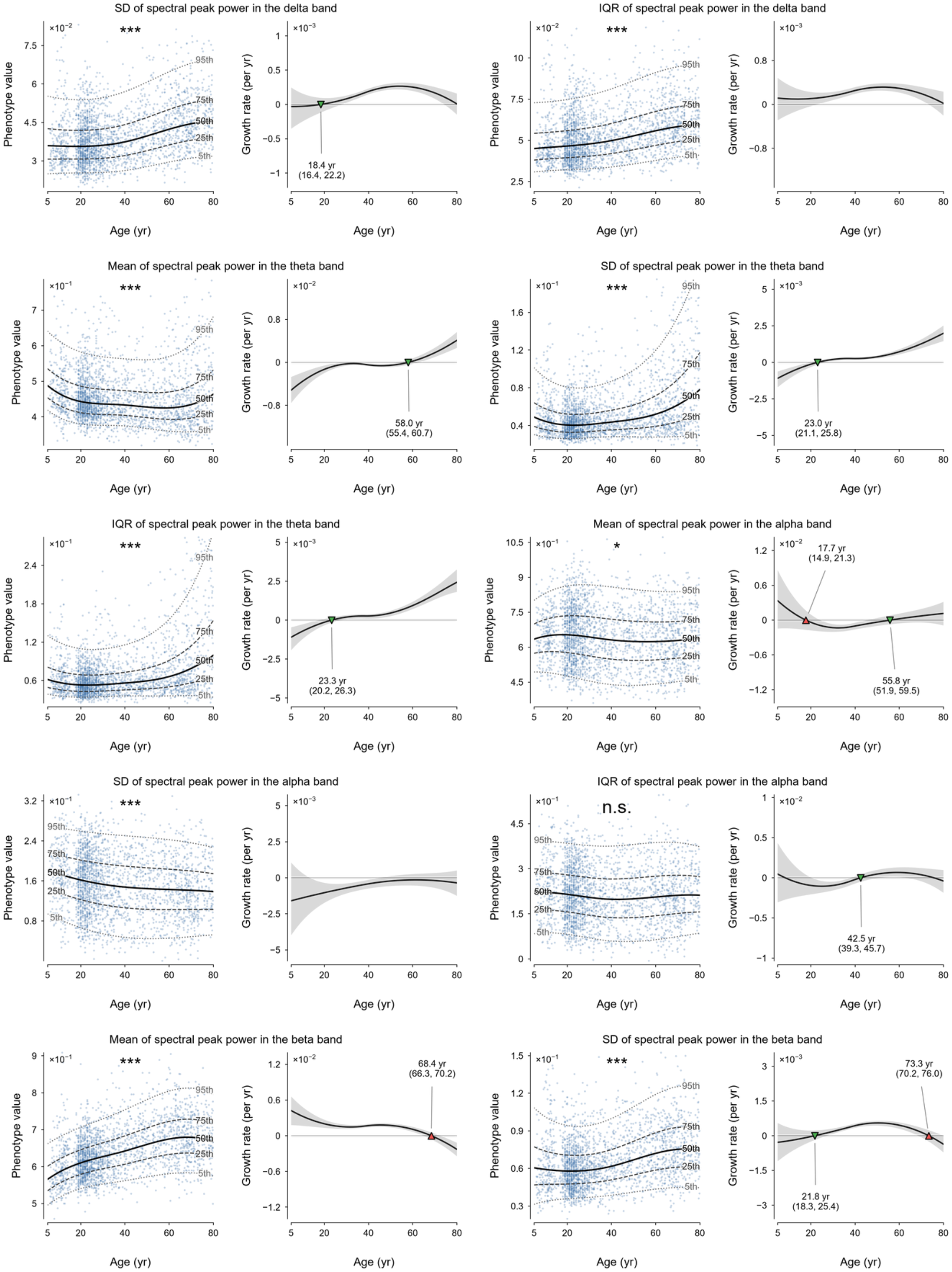

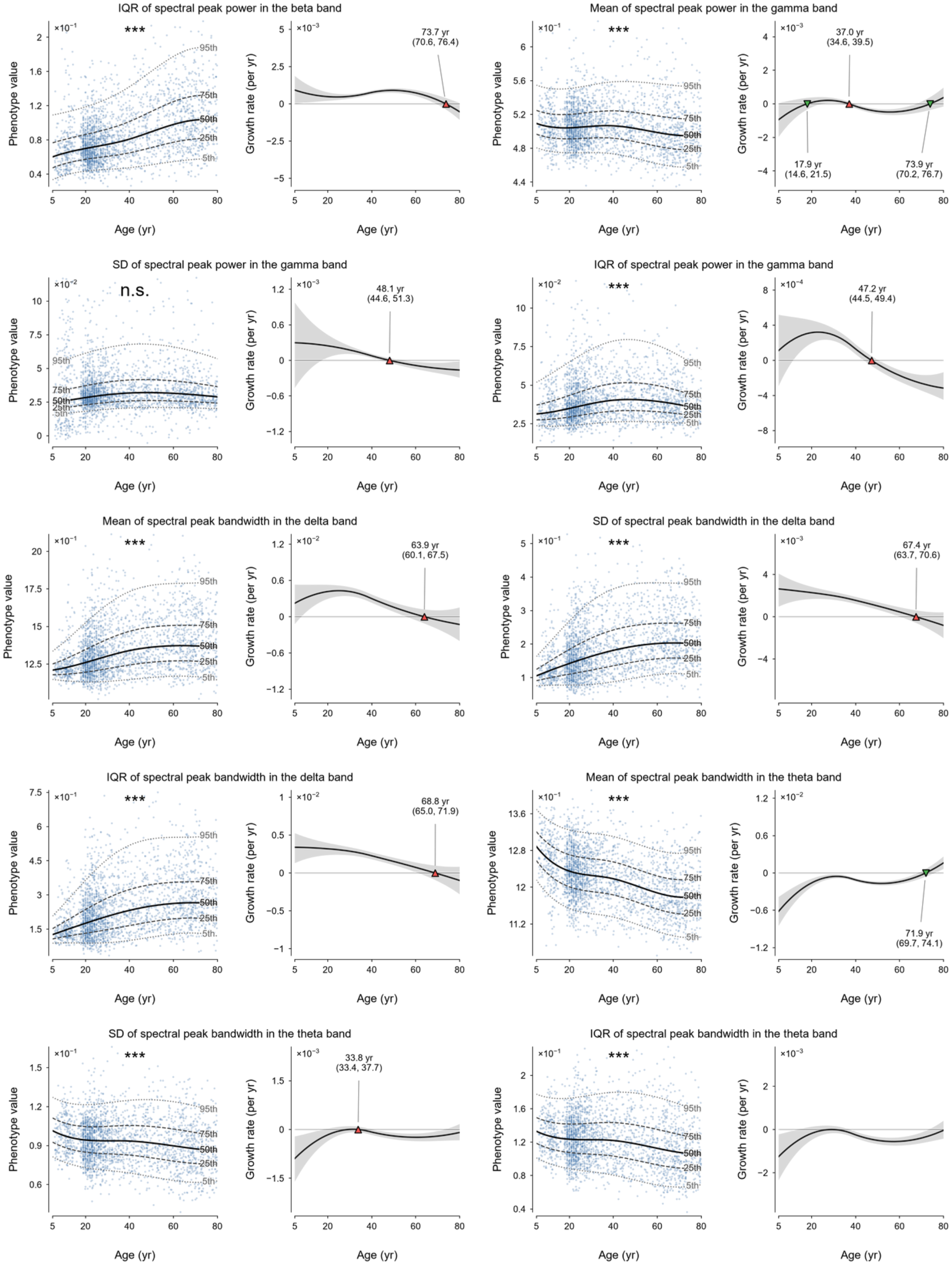

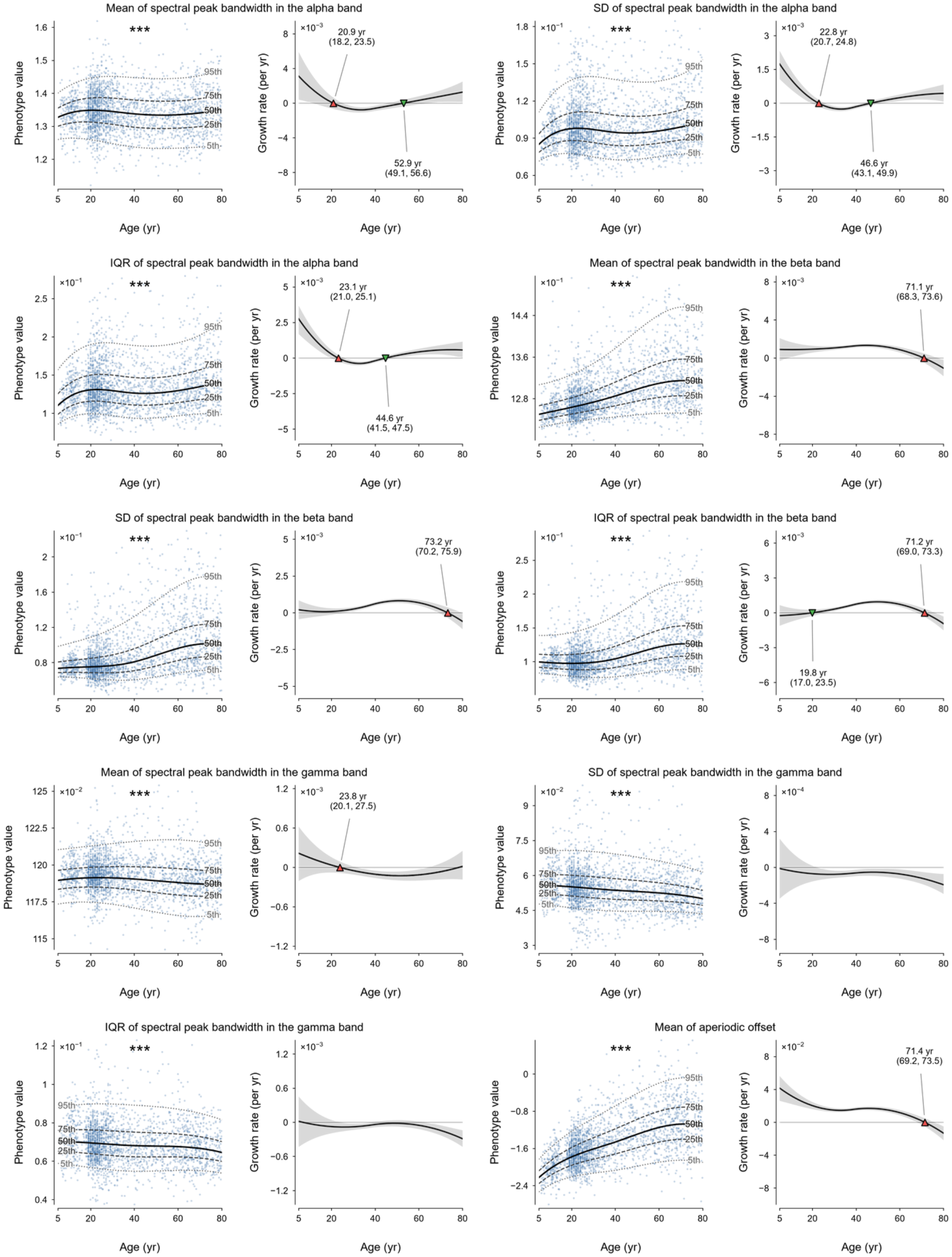

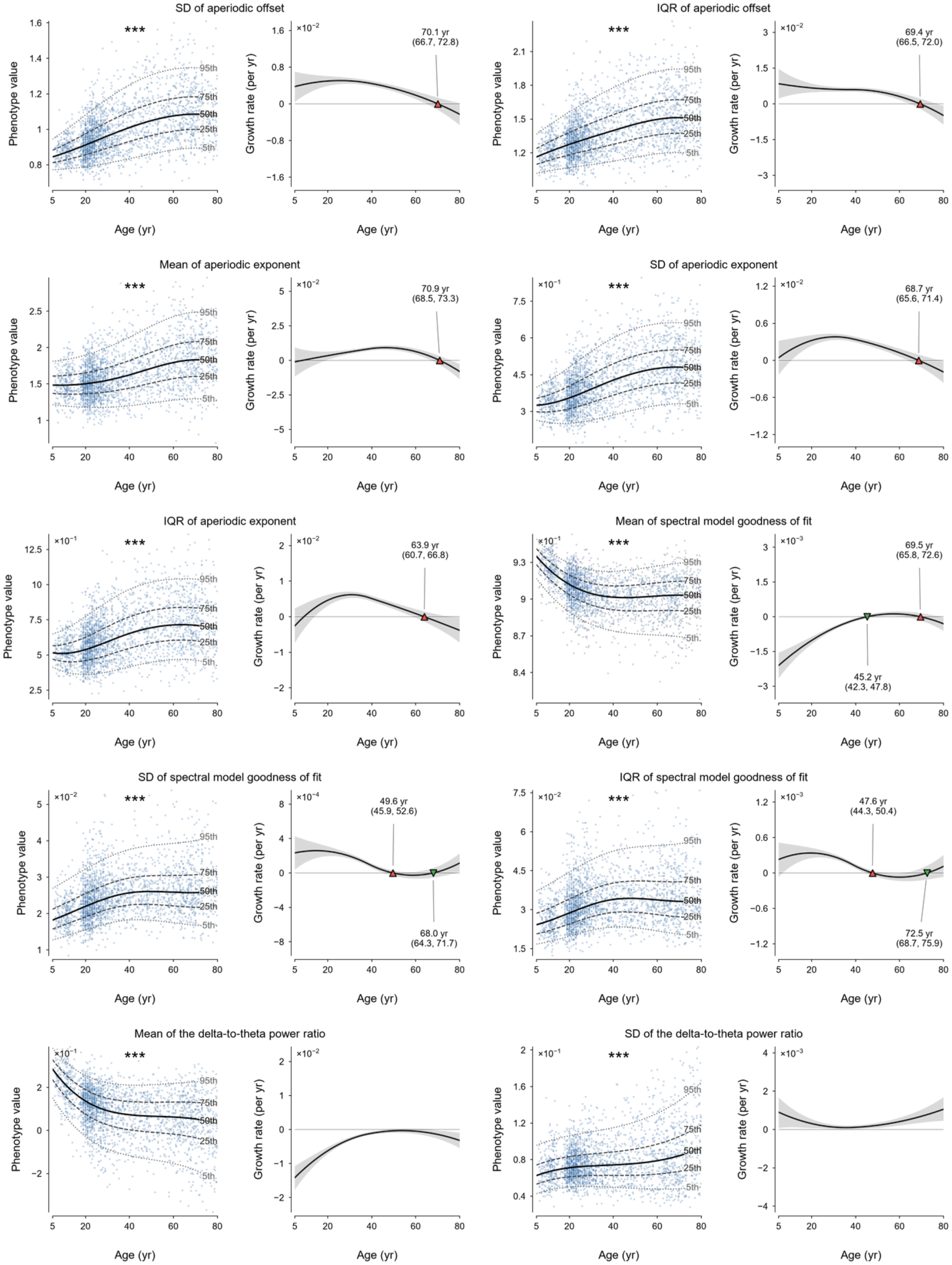

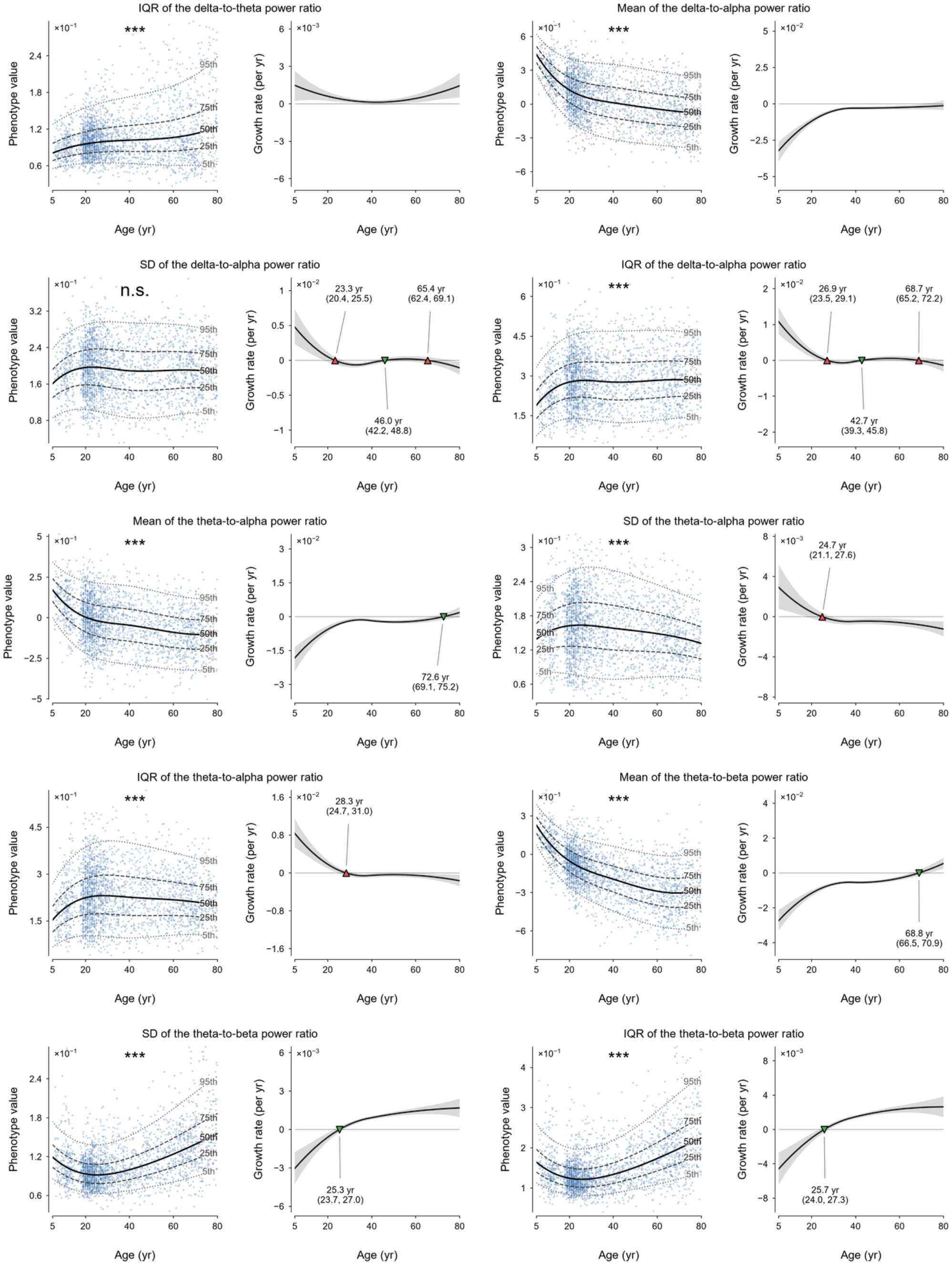

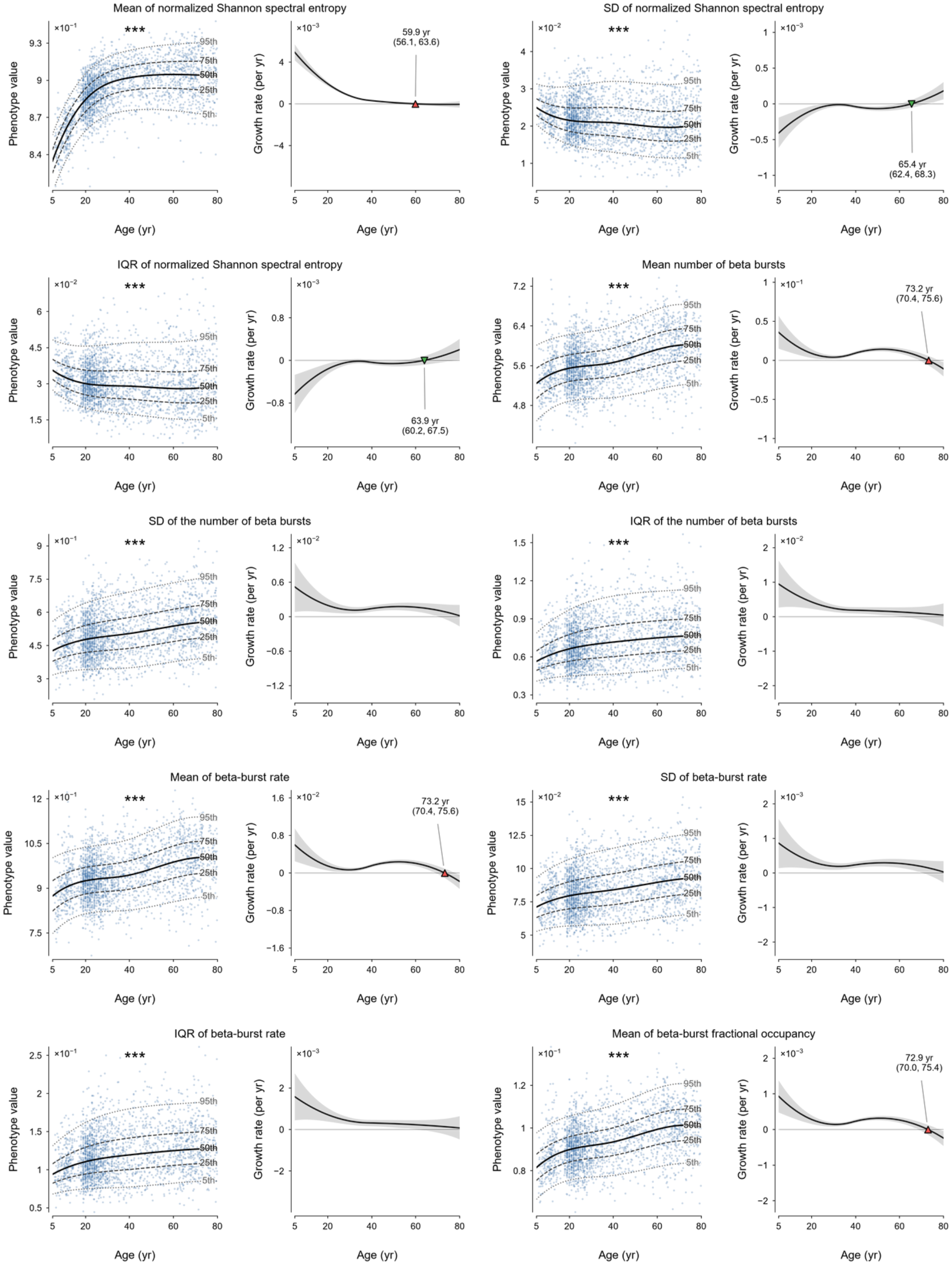

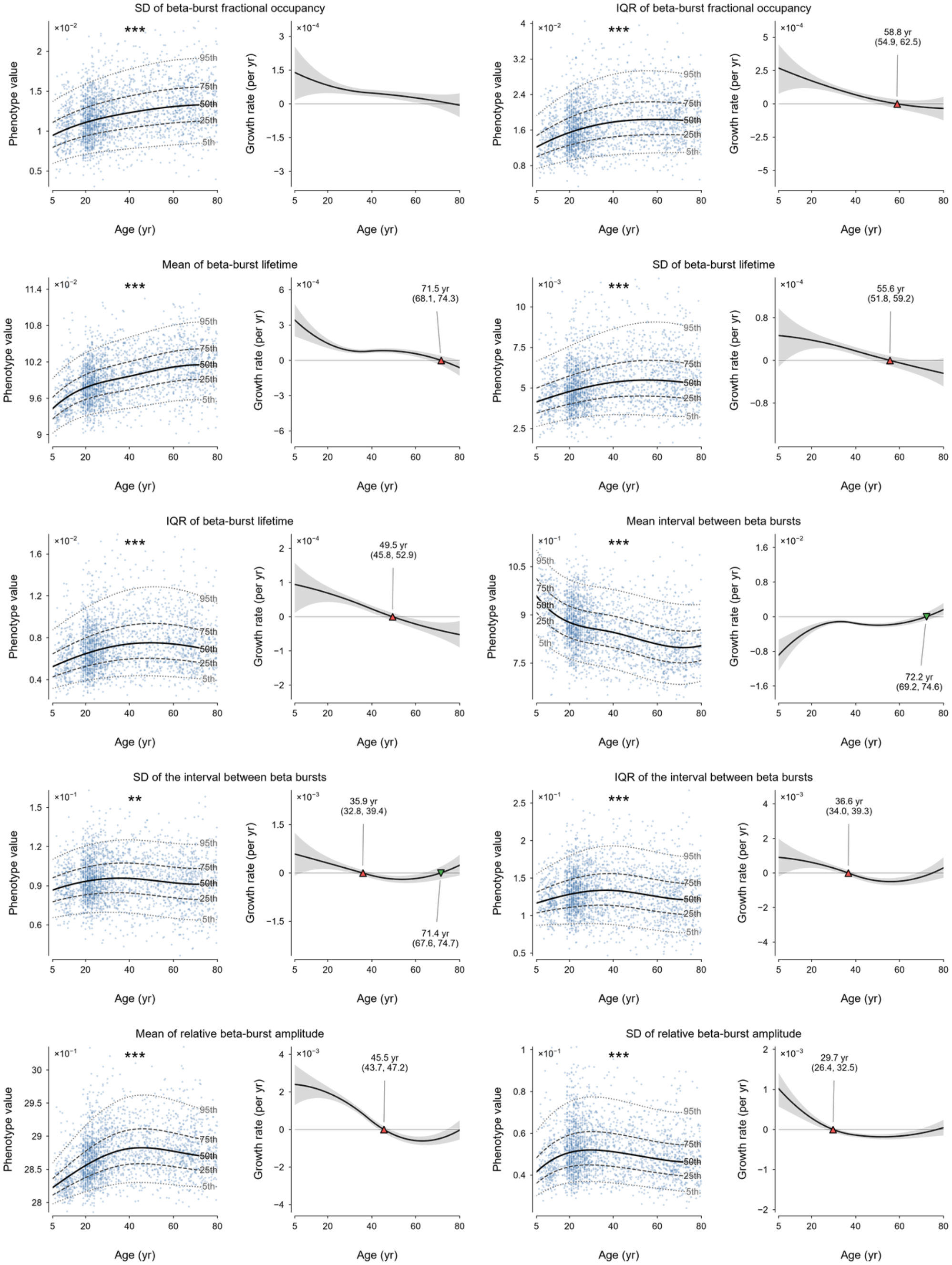

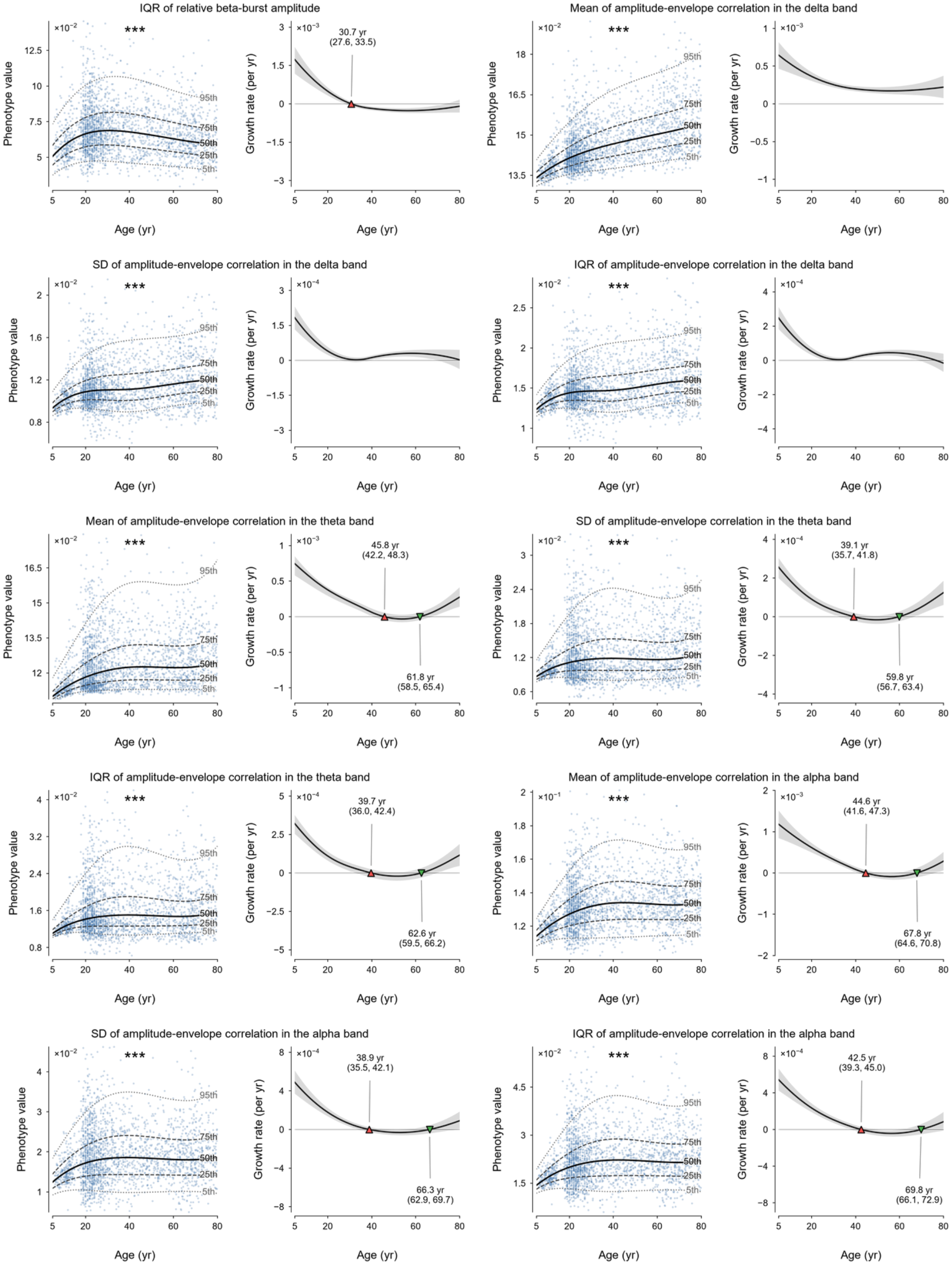

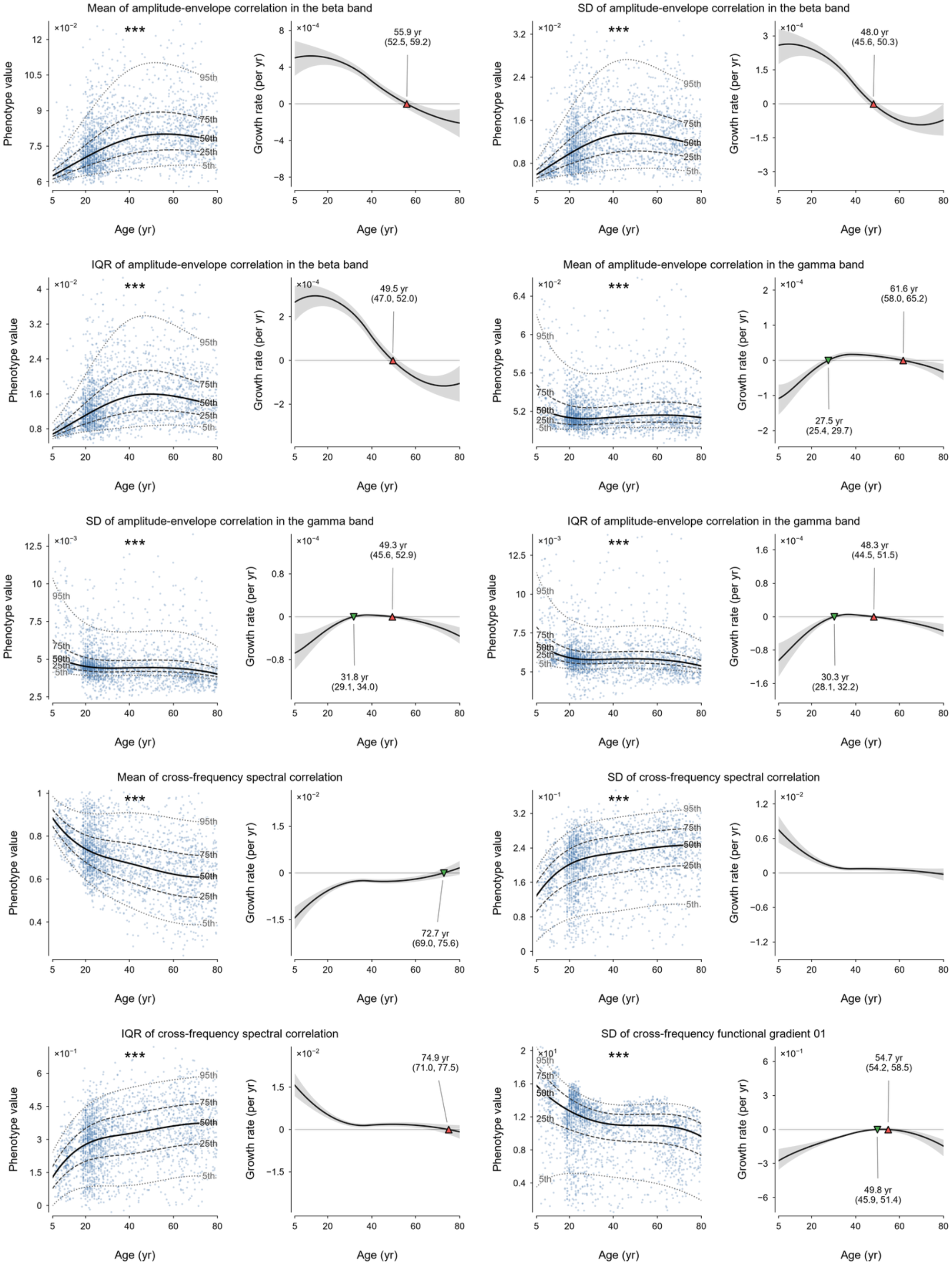

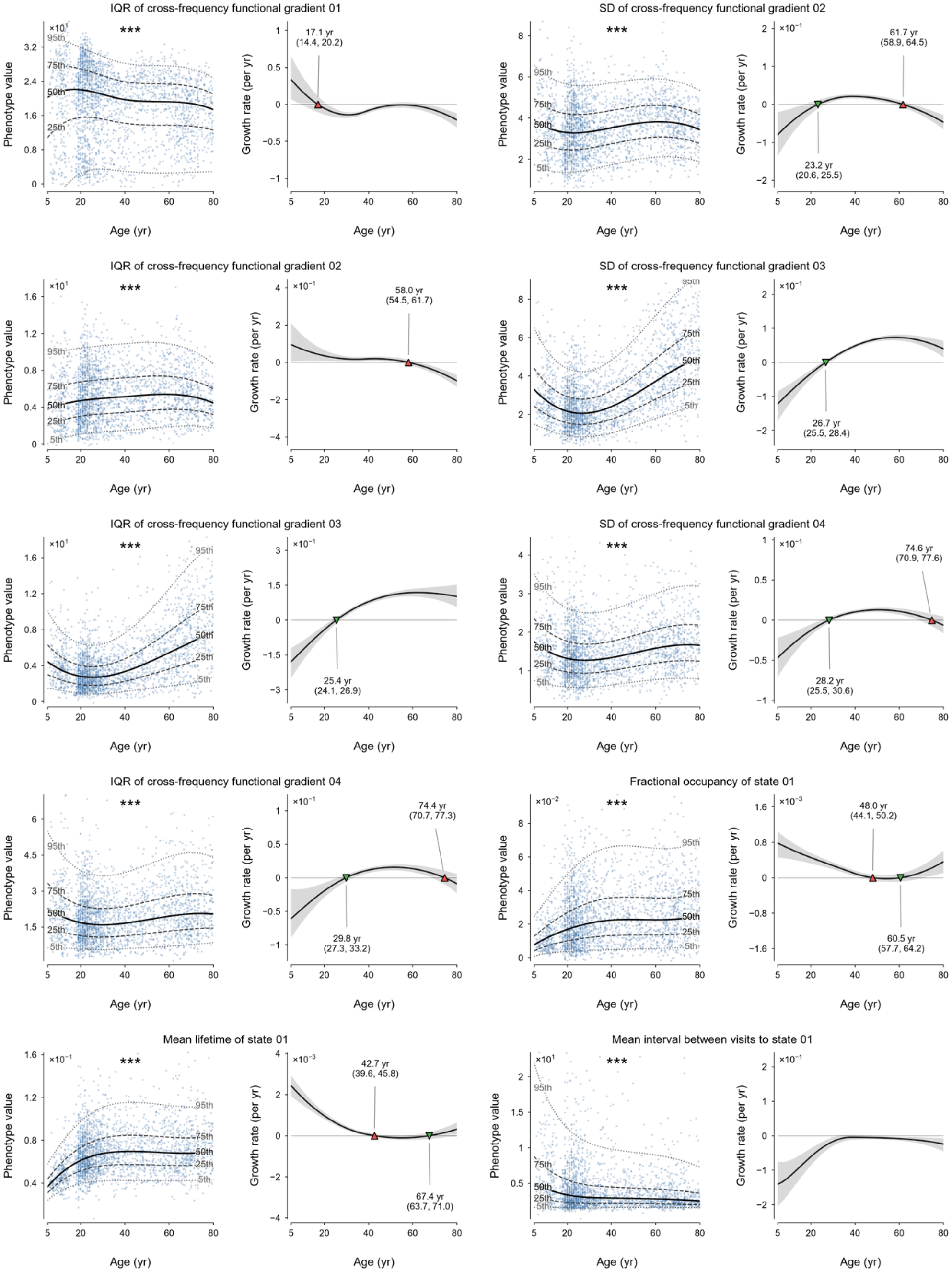

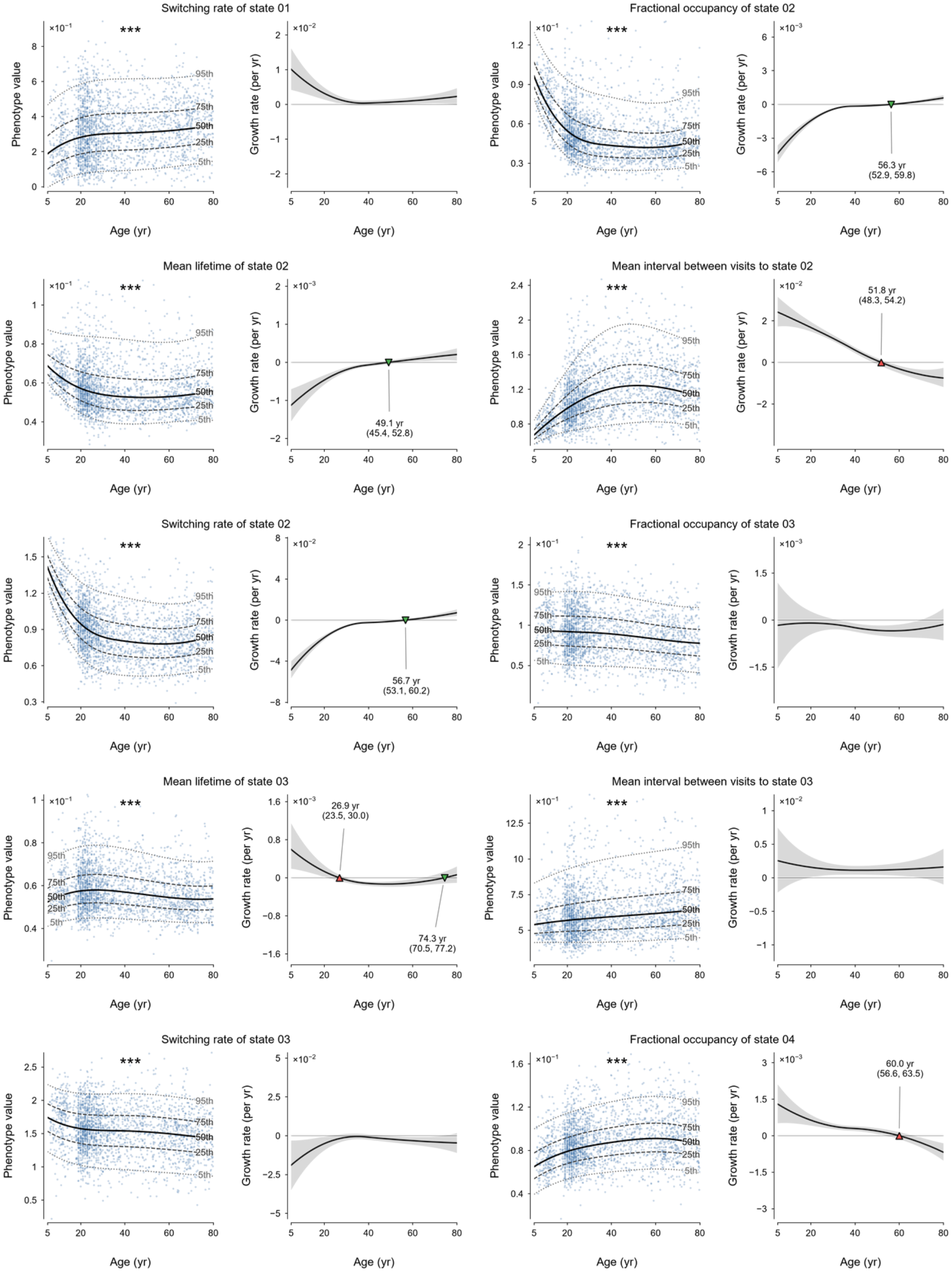

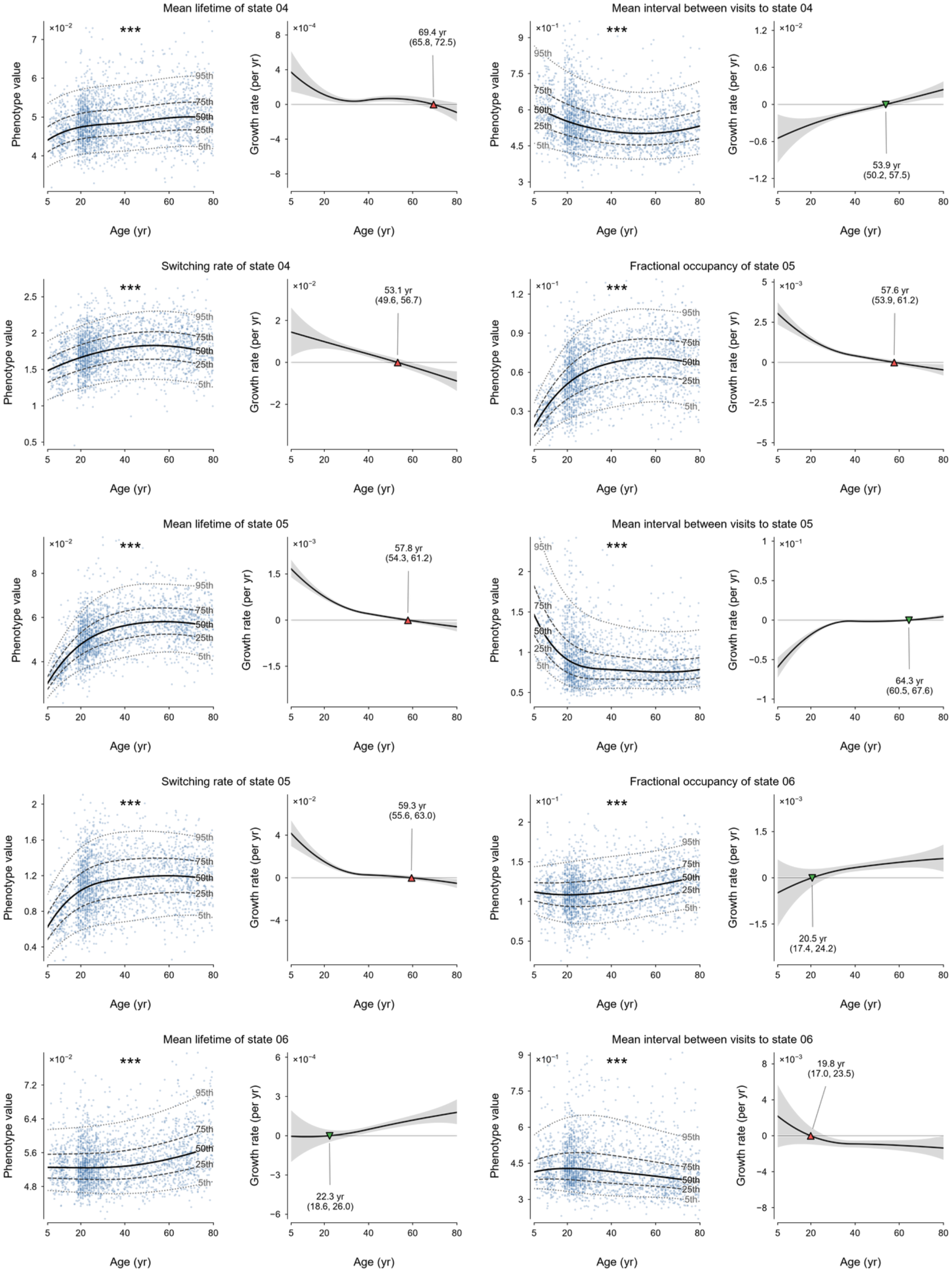

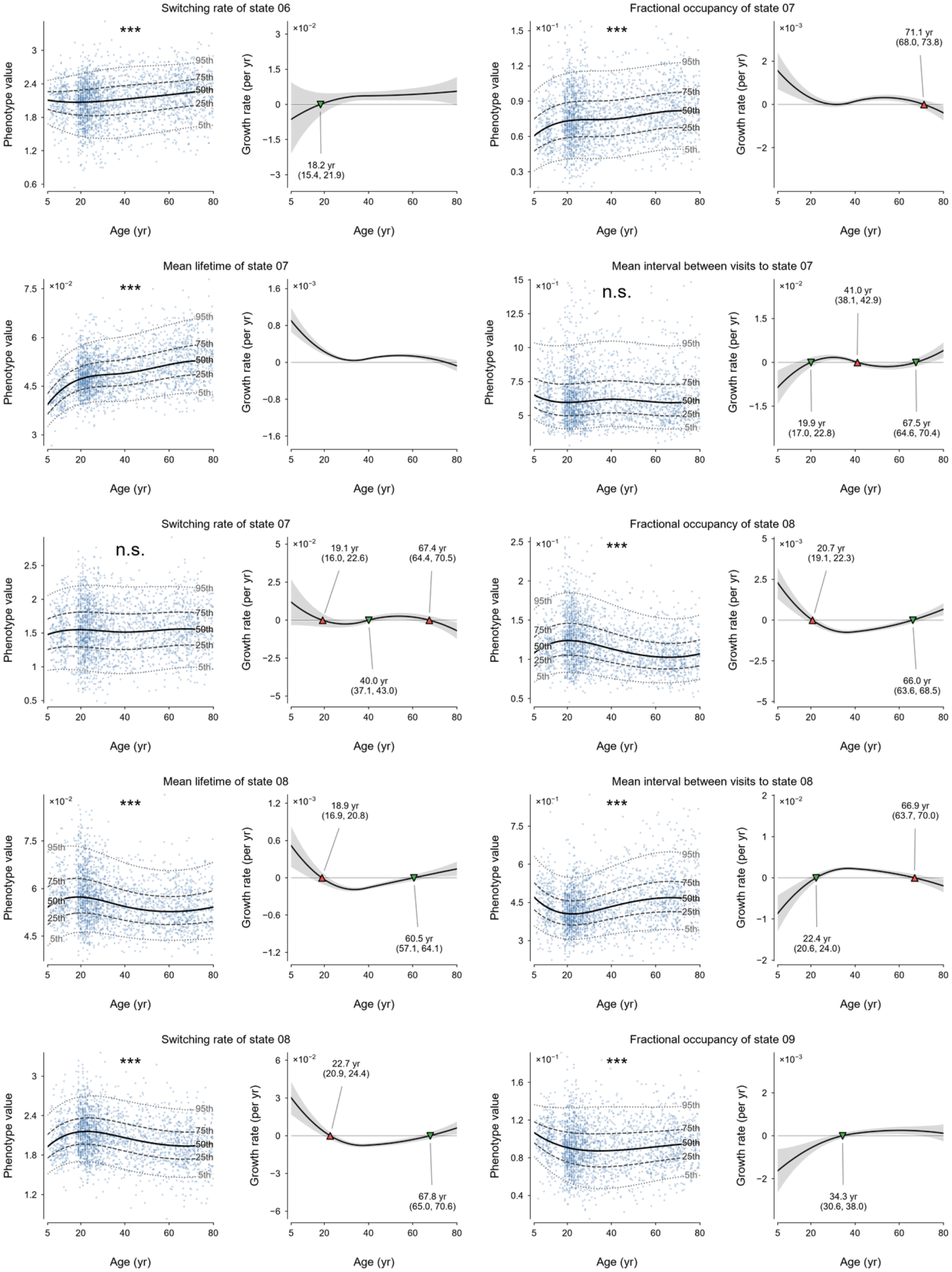

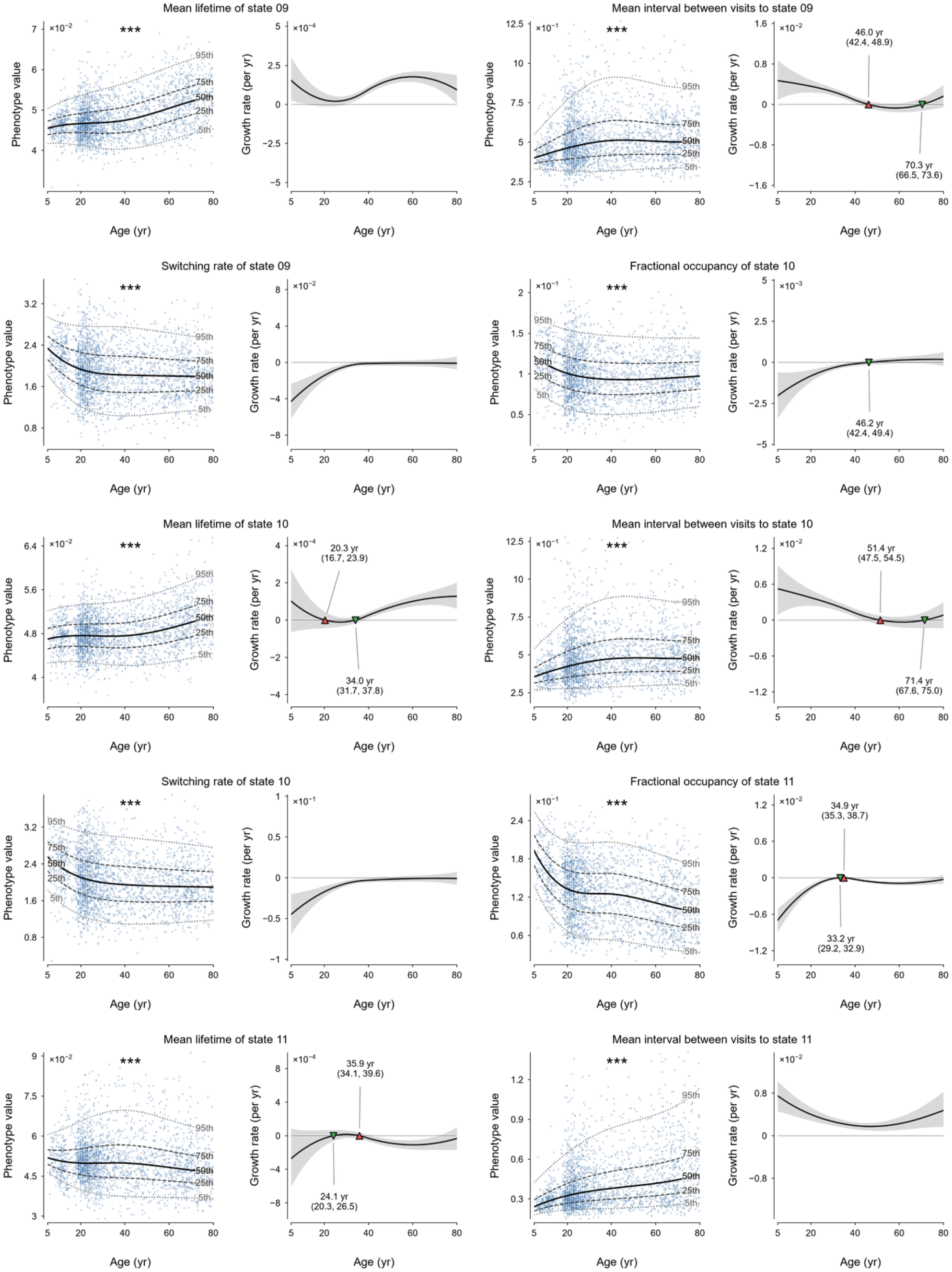

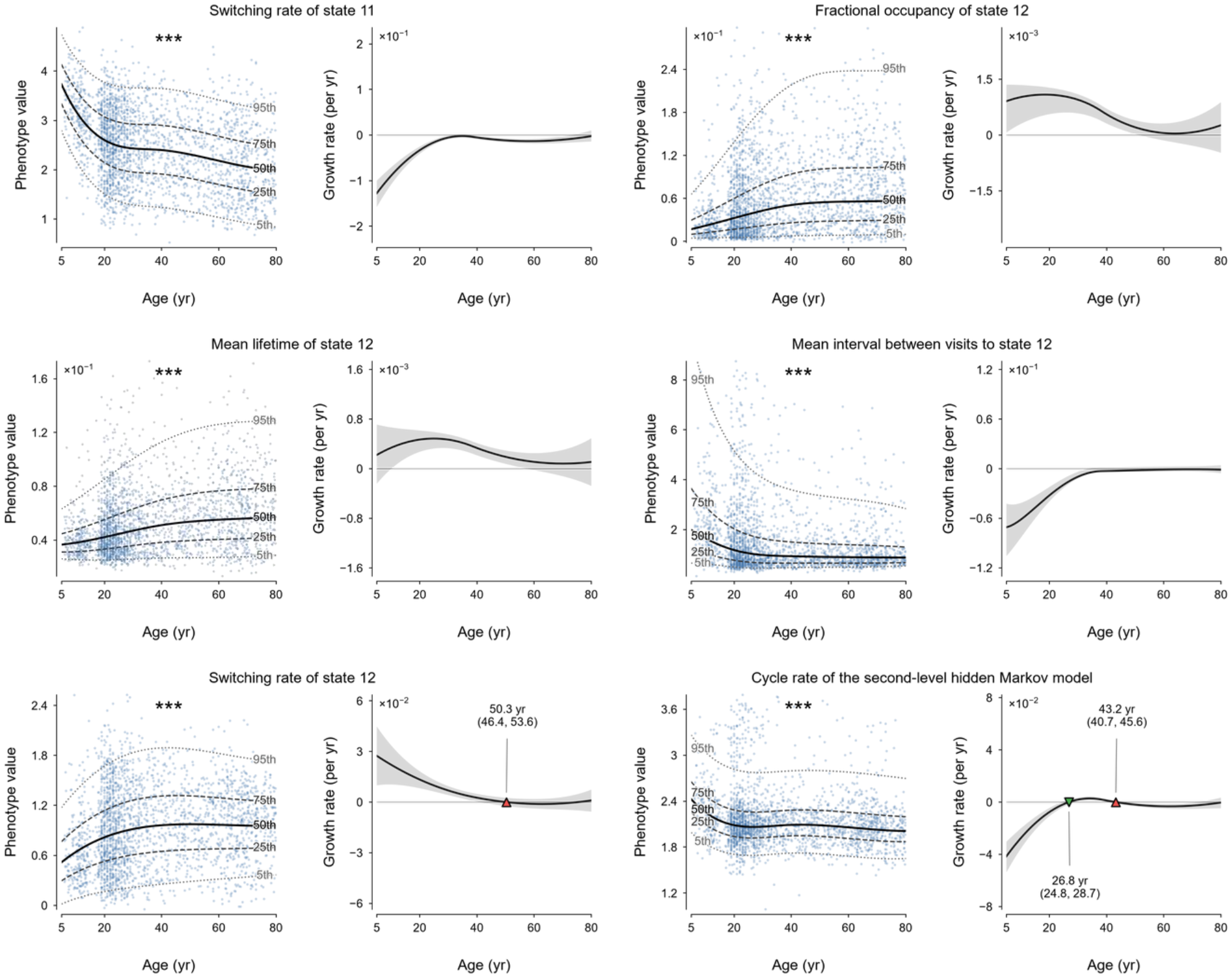

